# Biomolecular condensates control the translational fate of mRNA after endosomal rupture

**DOI:** 10.64898/2026.11.27.769703

**Authors:** Armin Ahnoud, Bisal Halder, Kevin P. Bohannon, Phyllis I. Hanson, Nils G. Walter

## Abstract

Messenger RNA (mRNA) therapeutics can prevent infectious disease and treat cancer, yet efficient cytosolic delivery and translation remain major challenges. How endosomal membrane rupture leads to productive mRNA translation remains poorly understood. Here, we detect mRNA cytosolic exposure and translation in living cells using a combination of MS2 mRNA tagging, SUperNova Tag (SunTag) mRNA translation imaging, the Galectin-9 (Gal-9) membrane-damage sensor, and correlative optical diffraction tomography. Cytosolic exposure is necessary but insufficient for productive translation. Although Gal-9 recruitment marks endosomal membrane damage, it does not predict the localization or translational fate of exposed mRNAs. We identify two condensate-forming RNA-binding proteins recruited within seconds to endosomal rupture sites that exert opposing effects on translation. Ras GTPase-activating protein-binding protein 1 (G3BP1) condenses on mRNAs as they are exposed to the cytosol and suppresses translation, whereas cytosolic Fused in Sarcoma (FUS) promotes it. Pseudouridine (Ψ) or N1-methylpseudouridine (m1Ψ) substitution reduces G3BP1 persistence at rupture sites while prolonging FUS residence. Pharmacological inhibition of G3BP1/2 assembly increases protein output from lipoplex- and lipid-nanoparticle (LNP) delivered mRNAs in cell lines and primary cells. These findings distinguish membrane damage from productive mRNA expression and identify RNA–protein assemblies as regulators of translation after cytosolic exposure.

## Introduction

mRNA has evolved from a laboratory reagent into a therapeutic modality, enabling the vaccines deployed during the COVID-19 pandemic and, more recently, candidates for cancer immunotherapy, protein replacement, and in vivo cell engineering^1–4^. Yet mRNA cannot cross the plasma membrane^5–8^ and is instead delivered via lipoplexes or lipid nanoparticles (LNPs) that enter cells by endocytosis and then traverse the endosomal membrane^1,3,9^. Only a small fraction of internalized mRNA reaches the cytosol and is translated, and escape from the endosome is widely held to be the rate-limiting step^6,10–12^. What defines productive mRNA endosomal escape events in space and time at the molecular level remains poorly understood^8,11^.

Progress on mRNA endosomal escape has been constrained by the available assays. Fixed-cell approaches lose dynamic information, particularly for transient events, whereas live-cell experiments have relied on internally fluorescently labeled mRNA that interferes with protein binding and translational output^11,13–16^. Endosomal membrane damage, reported by recruitment of galectins (Gal) to exposed lumenal glycans, is routinely used as a surrogate for mRNA cytosolic exposure (escape) without visualizing cytosolic exposure or translation of the mRNA itself^11,13^. Additionally, galectin-based assays do not capture all endosomal rupture/release events because mRNA has recently been shown to reach the cytosol without detectable galectin recruitment^17^.

Once exposed to the cytoplasm, mRNA chemistry also shapes the intracellular fate of the transcript. Substituting uridine with pseudouridine (Ψ) or N1-methylpseudouridine (m1Ψ) suppresses innate immune recognition and raises protein output, an insight that underpins current mRNA therapeutics^1,18^. Nucleoside modification can alter RNA processing, sensor engagement, and interactions with host proteins. Unmodified, double-stranded RNA (dsRNA)-containing in vitro-transcribed mRNA activates TLR3, TLR7, TLR8, and the cytosolic sensor PKR, driving eIF2α phosphorylation, translational arrest, and stress granule assembly, whereas Ψ and m1Ψ substitution can attenuate these responses^19–21^. Ψ modification has also been reported to be sufficient for extracellular mRNA export^22^ and to alter surveillance by factors such as TRIM25^23^. However, the full repertoire of proteins that assemble around a therapeutic mRNA when it enters the cytosol, and how that composition changes with different modifications, remains unknown.

Recent studies have shown that stress granules assemble at endolysosomal membranes damaged by chemical, physical, and bacterial insults, where they have been suggested to plug and stabilize membrane lesions and were recently shown to constrain antisense oligonucleotides (ASOs) within damaged endolysosomes^24,25^. The endosomal sorting complexes required for transport (ESCRT) component protein ALIX was shown to nucleate cytoprotective condensates at damaged lysosomes in response to calcium leakage^26^. Condensates also play an active role in regulating mRNA translation^27,28^, making them plausible contributors to the fate of a transcript emerging from a ruptured endosome. Whether they restrain or assist therapeutic mRNA translation remains unknown. Addressing this question requires an approach that reports, in the same cell and in real time, on membrane damage, exposure of mRNA to the cytosol, recruitment of condensate forming proteins, and the onset of translation.

Here, we combine single-molecule MS2-MCP mRNA-tagging and nascent-polypeptide SUperNova Tag (SunTag) reporter systems^29–32^ with a Gal-9 membrane-damage sensor and correlative optical diffraction tomography (ODT) to detect endosomal membrane damage, cytosolic mRNA exposure, and the onset of translation from individual lipoplexes and lipid nanoparticles (LNPs). We find that cytosolic exposure is necessary but not sufficient for mRNA translation. Following LNP uptake, the number of Gal-9-marked damaged endosomes correlates with the number of cytosolically exposed mRNA puncta; however, mRNAs colocalizing with Gal-9 are rarely translated. Instead, exposed mRNA partitions into subpopulations with different translational fates. We identify two condensate-forming RNA-binding proteins recruited to these sites that exert opposing effects on translation. Ras GTPase-activating protein-binding protein 1 (G3BP1) rapidly (within seconds) assembles into condensates around exposed mRNA, where it restrains translation; this condensate persistence is reduced by Ψ and m1Ψ substitution of uridine. Conversely, cytosolic Fused in Sarcoma (FUS) is recruited to mRNA exposure sites and is required for efficient translation, with its persistence extended by mRNA modification. Thus, condensate formation at Gal-9-marked damaged endosomes defines a post-rupture checkpoint that helps determine the translational fate of delivered mRNA and is pharmacologically accessible. Consistent with this model, inhibiting G3BP1/2 assembly increases protein output from both lipoplex- and LNP-delivered mRNA without increasing endosomal damage. These findings establish intracellular mRNA delivery as a two-step process in which endosomal membrane rupture is followed by the assembly of mRNA protein condensates that govern translation, revealing a post-rupture checkpoint that can be targeted to improve the efficacy of mRNA therapeutics.

## Results

### Cytosolic exposure of mRNA is necessary but not sufficient for translation

To investigate the intracellular fate of delivered mRNA, we first examined the intracellular fate of an mRNA encoding dCas9 fused to FokI and lacking a 3′ untranslated region (UTR) to minimize post-transcriptional regulation^33^. The mRNA was synthesized by in vitro transcription with complete Ψ modification and fluorophore-labeled between the coding sequence and poly(A) tail using our previously established method that preserves translational competence^15^ (Extended Data Fig. 1a,b). To monitor endosomal membrane damage, we generated a stable U2OS cell line expressing mEGFP–Gal-9 (Extended Data Fig. 1c,d) and delivered the modified mRNA using Lipofectamine MessengerMax formulated lipoplexes (Lipo). Correlative ODT and fluorescence microscopy (Fig. 1a and Supplementary Video 1) enabled simultaneous visualization of cells, lipoplexes, and mRNA cargo, while mEGFP–Gal-9 recruitment provided a readout of endosomal membrane damage. Strikingly, the majority of mRNA molecules remained associated with Gal-9-positive sites following endosomal membrane damage (Fig. 1a).

**Fig. 1.**
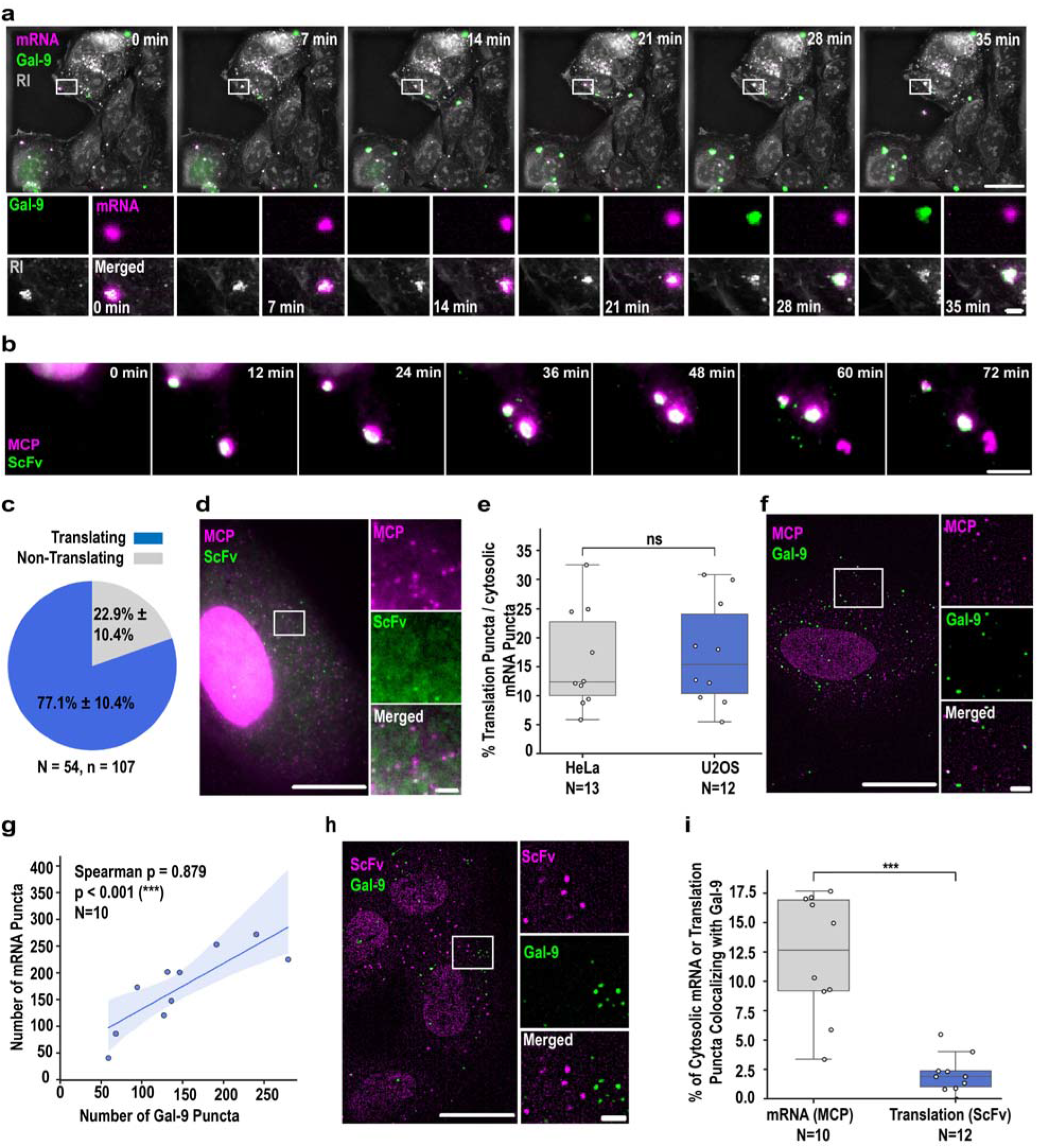
Cytosolic exposure of delivered mRNA is necessary but not sufficient for translation. **a,** Correlative optical diffraction tomography (ODT) and fluorescence imaging of U2OS cells expressing mEGFP–Gal-9 after delivery of fluorescently labeled Ψ-modified dCas9–Fok1 mRNA lacking a 3′ UTR. mRNA is labeled between the coding sequence and poly(A) tail. Gal-9 recruitment marks endosomal damage, whereas the refractive-index (RI) image shows the lipid component of the lipoplex and the cell. Boxed regions are magnified below. **b,** Time-lapse imaging of MCP–Halo and ScFv–sfGFP in U2OS cells following lipoplex-mediated delivery of SunTag–MS2 reporter mRNA. MCP accumulation marks cytosolic mRNA exposure, followed by ScFv accumulation at translating reporter mRNA. **c,** Fraction of cytosolically exposed mRNA puncta with or without detectable translation. A total of 107 events from 54 cells were analyzed across three independent experiments. **d,e,** Imaging of cytosolically exposed mRNA and translation following SM-102 LNP delivery (d), and the fraction of exposed mRNA puncta with detectable translation at 2–3 h after delivery in HeLa and U2OS cells. **f,g,** Simultaneous imaging of MCP-labeled mRNA and Gal-9 after LNP delivery in U2OS cells (f), and correlation between the numbers of MCP-positive and Gal-9-positive puncta per cell (g; 10 cells across three independent experiments; Spearman’s rank correlation). **h,i,** Simultaneous imaging of ScFv-marked translation sites and Gal-9 after LNP delivery (h), and the percentages of MCP-positive mRNA puncta and ScFv-positive translation puncta colocalizing with Gal-9 (i; 10 and 12 cells, respectively, across three independent experiments). Scale bars, 20 µm (a, d, f, h, overviews), 2 µm (a, d, f, h, magnified views) and 5 µm (b). Box plots and individual cell values are shown. Summary error estimates are s.e.m. unless otherwise indicated. Two-sided Welch’s t-tests were used for the comparisons in e and i. N denotes the number of analyzed cells and n the number of analyzed events. For each reported n value, events were analyzed across at least three biological replicates. ns, not significant (P > 0.05); *P ≤ 0.05; **P ≤ 0.01; ***P ≤ 0.001; ****P ≤ 0.0001.

This observation, together with previously reported limitations of live-cell assays for monitoring endosomal escape^11,34^, motivated us to develop an approach to directly monitor cytosolic mRNA exposure and translation. We built on established single-molecule methods for visualizing cytosolic mRNA localization and nascent protein synthesis^30–32,35,36^. Specifically, we designed an mRNA reporter encoding 24 GCN4 repeats, which are recognized by a single-chain variable fragment (ScFv) to label nascent polypeptides through the SunTag system^32^, followed by Renilla luciferase fused to an FKBP12-derived destabilization domain (DD) that can be stabilized by the ligand Shield-1^37^. We further incorporated 24 MS2 stem-loops into the 3′ UTR to monitor cytosolic mRNA exposure through binding of MS2 coat protein (MCP) fusion proteins^36^, together with a 120-bp segmented poly(A) tail to enhance mRNA stability^38^ (Extended Data Fig. 1e). The resulting mRNA was synthesized by in vitro transcription with all uridines replaced by Ψ.

We delivered this reporter mRNA into Gal-9-expressing U2OS cells transiently expressing MCP-Halo and performed correlative ODT and fluorescence microscopy. MCP-Halo was recruited to mRNA puncta only after Gal-9 recruitment, consistent with MCP binding reporting cytosolic accessibility following endosomal membrane damage. As observed for the initially tested mRNA cargo, most cytosolically exposed mRNA remained localized near Gal-9-positive sites rather than dispersing throughout the cytoplasm (Extended Data Fig. 1f). To exclude the possibility that this confinement was caused by the nuclear localization signal (NLS) in MCP-Halo, we generated an NLS-free MCP-Halo construct and stably expressed it in Gal-9-expressing U2OS cells. Correlative ODT again revealed substantial retention of exposed mRNA at sites of endosomal damage. However, because the NLS-free construct yielded a lower signal-to-noise ratio, we used the commonly employed NLS-containing MCP-Halo construct in subsequent experiments (Extended Data Fig. 1g).

We next asked whether mRNA retained at sites of endosomal damage could undergo translation or whether dispersal into the cytoplasm was required. We therefore generated a U2OS cell line expressing MCP-Halo and SunTag ScFv fused to sfGFP (Extended Data Fig. 1h). Following lipoplex-mediated delivery, we observed robust translation from mRNAs that remained localized at sites of cytosolic exposure (Fig. 1b and Supplementary Video 2). Nevertheless, cytosolic exposure did not invariably lead to translation: 77.1% of mRNA puncta were translationally active, whereas 22.9% showed no detectable translation (Fig. 1b,c). To exclude the possibility that MCP-Halo contributed to this localized translation, we electroporated wild-type U2OS cells with ScFv-sfGFP and again observed translation localized to sites of endosomal damage (Supplementary Video 3). Similarly, a U2OS cell line stably expressing Gal-9 and ScFv-Halo exhibited localized mRNA translation at these sites (Supplementary Video 4). We observed the same behavior in UMUC3 cells (Supplementary Video 5).

We next investigated whether cytosolic mRNA exposure and translation could also be detected following delivery via LNPs. We encapsulated our Ψ modified reporter mRNA, synthesized using a mutant T7 polymerase to reduce dsRNA contamination^39^, in LNPs formulated with the SM-102 ionizable lipid (Extended Data Fig. 2a,b). At 2-3 h after transfection, we detected both cytosolically exposed mRNA and its translation (Fig. 1d). At any given time, 12–15% of cytosolically exposed mRNA puncta were translationally active, with no significant difference between the U2OS and HeLa cells stably expressing the MCP-Halo/SunTag double reporter system (Fig. 1e and Supplementary Videos 6 and 7). The number of Gal-9-positive puncta was also strongly correlated with the number of cytosolically exposed mRNA puncta (Fig. 1f,g). Importantly, however, exposed mRNA molecules were not functionally homogeneous. Approximately 12.5% remained associated with Gal-9-positive damage sites, which rarely colocalized with translation signals detected by ScFv (Fig. 1f–i and Supplementary Videos 8 and 9).

Gal-9 recruitment is widely used as a marker of endosomal membrane damage and has been assumed to report a major route of LNP cargo delivery to the cytosol. The limited translation of mRNA associated with Gal-9-positive damage sites indicates that membrane damage and cytosolic exposure alone do not ensure productive mRNA delivery, consistent with the low overall efficiency of endosomal escape reported for LNPs^11^. Notably, our observations reveal distinct relationships between endosomal damage and translation for the two delivery systems. Whereas mRNA delivered via positively charged lipoplexes frequently undergoes translation while remaining localized at sites of endosomal damage, LNP-delivered mRNA associated with Gal-9-positive sites is rarely translationally active. This finding does not exclude productive delivery through pathways that do not elicit detectable Gal-9 recruitment. Moreover, the extent of mRNA retention and productive translation is likely to depend on LNP formulation, including the ionizable lipid structure. Nevertheless, the persistence of exposed mRNA at sites of endosomal damage, together with its distinct translational fate, prompted us to investigate the molecular mechanisms that confine cytosolically exposed mRNAs and regulate their translation.

### G3BP1 accumulates at sites of endosomal rupture independently of PKR activation

Retention of cytosolically exposed mRNA at ruptured endosomes suggested that cytosolic factors capture transcripts as they emerge. Stress granules have been reported to assemble at lysosomal membranes damaged by chemical, physical, and bacterial insults^24,25^. In addition, the ESCRT-associated protein ALIX and its partner ALG2 are recruited to such sites, where calcium leakage has been proposed to promote condensate formation^26^. We therefore examined whether RNA-binding proteins with condensate-forming activity are recruited to sites of mRNA endosomal rupture and whether their recruitment depends on mRNA modification.

In vitro-transcribed mRNA can trigger global stress granule formation and translational shutdown through PKR activation, often driven by contaminating dsRNA^19,20^. To distinguish this cell-wide stress response from events localized to individual damaged endosomes, we generated Ψ- and m1Ψ-modified reporter mRNAs using an engineered T7 RNA polymerase, alongside unmodified mRNA produced using wild-type T7 RNA polymerase as a positive control for innate immune activation (Extended Data Fig. 2a,c). Enzyme-linked immunosorbent assay (ELISA) revealed negligible dsRNA contamination in the modified mRNA preparations, yet significant contamination in the unmodified control (Extended Data Fig. 2d), as expected. Immunoblotting showed low but measurable PKR phosphorylation following delivery of unmodified mRNA, whereas neither Ψ nor m1Ψ mRNA induced significant PKR phosphorylation following delivery by either lipoplexes or LNPs (Fig. 2a). Thus, under our delivery conditions, modified mRNA does not elicit a substantial global PKR-dependent stress response, allowing us to examine molecular changes at individual endosomal rupture sites largely independently of PKR activation.

**Fig. 2.**
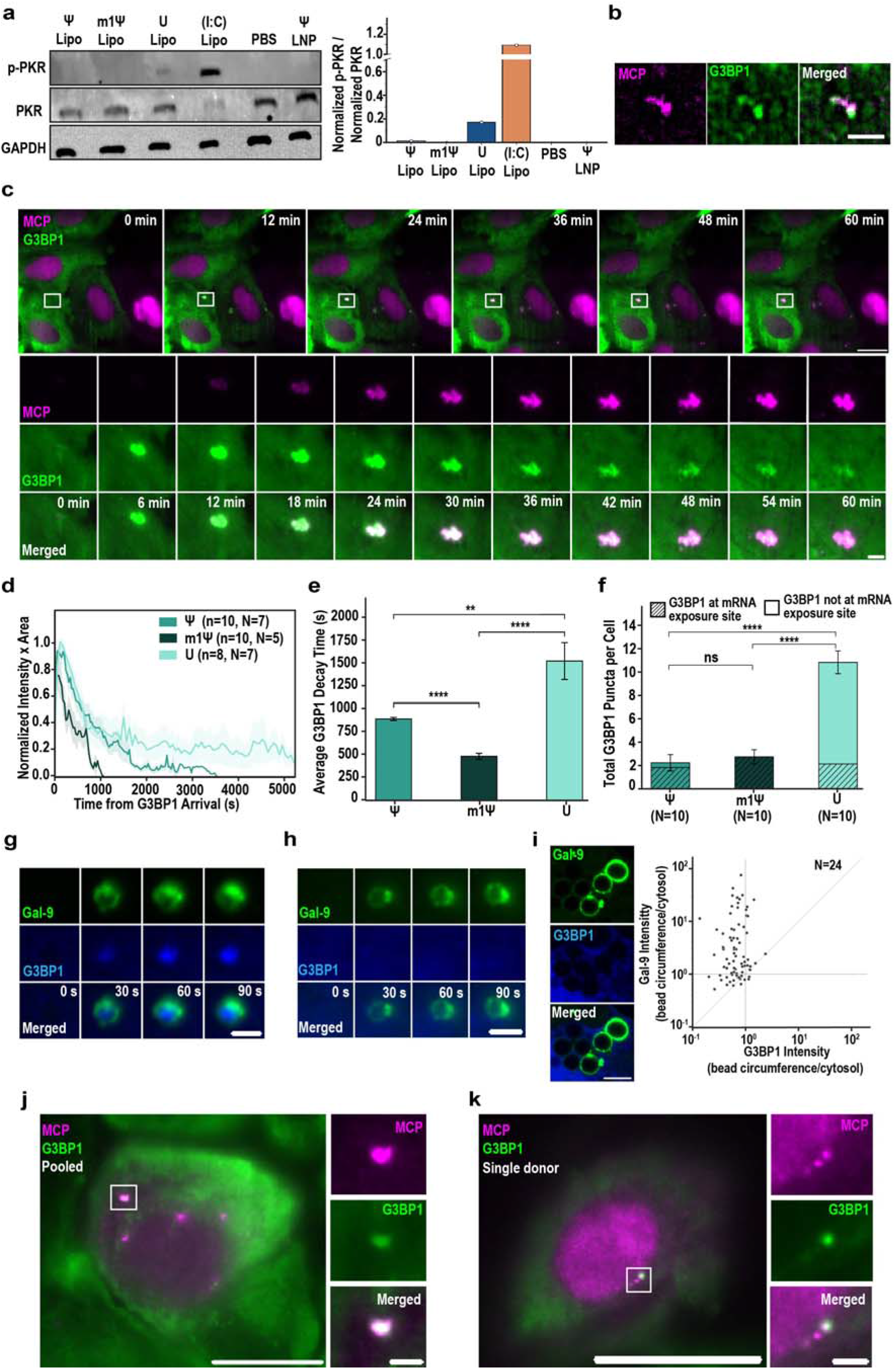
Modified mRNA recruits transient G3BP1 assemblies at cytosolic exposure sites. **a,** A representative immunoblot and densitometry of PKR phosphorylation following lipoplex or LNP delivery of Ψ-modified, m1Ψ-modified or unmodified mRNA. Poly(I:C) and PBS are controls; GAPDH is the loading control. **b,** Confocal imaging of U2OS cells expressing MCP–Halo after delivery of Ψ-modified reporter mRNA and immunostaining for G3BP1. **c,** Live cell imaging of MCP–Halo/mEGFP–G3BP1-expressing U2OS cells, showing G3BP1 accumulation at cytosolic mRNA-exposure sites. Boxed regions are magnified below. **d,** Mean background-subtracted G3BP1 integrated intensity, normalized to the maximum of each event. Shading indicates s.e.m. across events. **e,** Amplitude-weighted average G3BP1 lifetimes from single-exponential fits for Ψ and m1Ψ and double-exponential fits for unmodified mRNA. Error bars are approximate propagated standard errors, assuming uncorrelated fitted parameters. Approximate two-sided Wald tests with Holm correction were used for three pairwise comparisons. Ψ: 10 events from 7 cells; m1Ψ: 10 events from 5 cells; unmodified: 8 events from 7 cells across 3 independent experiments. **f,** Number of G3BP1 granules localized to mRNA-exposure sites after delivery of Ψ-modified, m1Ψ-modified or unmodified mRNA (N=10 cells per condition) from 3 independent experiments. Two-sided Welch’s t-tests were performed without correction for multiple comparisons. **g,** Gal-9 and G3BP1 imaging following delivery of Ψ-modified dCas9–Fok1 mRNA lacking a 3′ UTR. **h,i,** Gal-9/G3BP1 imaging after siRNA (h) or Lipofectamine-coated bead (i) delivery. In i, fluorescence enrichment is measured at the bead circumference relative to cytosol. **j,k,** G3BP1 immunostaining after reporter-mRNA delivery in MCP–Halo-expressing primary normal human epidermal keratinocytes (NHEKs) from pooled donors (j) or a single donor (k). Scale bars, 20 µm (c, j, k, overviews), 2 µm (b, c, g, h, j, k, magnified views), and 5 µm (i). Error bars indicate s.e.m. unless otherwise specified. Other comparisons use two-sided Student’s t-tests. N denotes the number of analyzed cells and n the number of analyzed events. For each reported n value, events were analyzed across at least three biological replicates unless specified otherwise. ns, not significant (P > 0.05); *P ≤ 0.05; **P ≤ 0.01; ***P ≤ 0.001; ****P ≤ 0.0001.

We next asked whether condensate-associated RNA-binding proteins accumulate at sites of mRNA exposure. Following transfection of U2OS cells stably expressing MCP-Halo with Ψ mRNA, immunostaining revealed recruitment of G3BP1 to sites of cytosolic mRNA exposure (Fig. 2b), consistent with its previously reported association with endolysosomal damage sites^24^.

To resolve the dynamics of this recruitment in living cells, we electroporated MCP-Halo-expressing cells with an mEGFP–G3BP1 expression construct and, 36-48 h later, transfected them with mRNA-lipoplexes. G3BP1 accumulated on mRNA immediately upon its exposure to the cytosol, irrespective of modification. However, the extent and persistence of recruitment depended on modification, with m1Ψ-modified mRNA exhibiting the least G3BP1 accumulation, followed by Ψ-modified and unmodified, dsRNA-contaminated mRNAs (Fig. 2c,d and Supplementary Videos 10–12). Consistent with these observations, kinetic analysis revealed progressively slower G3BP1 disassembly from m1Ψ-, Ψ, and unmodified mRNA (Fig. 2d,e and Extended Data Fig. 2e–j). Notably, disassembly from unmodified mRNA was best described by a biphasic process, comprising an initial phase with kinetics comparable to those observed for m1Ψ-modified mRNA, followed by a substantially slower decay (Extended Data Fig. 2k). In addition to G3BP1 recruitment at rupture sites, unmodified, dsRNA-contaminated mRNA induced the formation of large G3BP1-positive granules throughout the cytoplasm, whereas Ψ- and m1Ψ-modified mRNAs produced G3BP1 signals predominantly at sites of endosomal damage (Fig. 2f and Extended Data Fig. 2l,m). These observations distinguish the localized G3BP1 response to cytosolic mRNA exposure from the more widespread stress granule response associated with PKR activation.

To exclude potential contributions from the reporter architecture, we repeated the experiment with Ψ-modified dCas9-fok1 mRNA lacking both a 3’UTR and fluorophore labeling. G3BP1 recruitment to endosomal damage sites persisted (Fig. 2g and Supplementary Video 13), demonstrating that this response does not require the MS2 array, the reporter mRNA sequence or fluorophore labeling. Conversely, endosomes damaged by lipofectamine-coated beads or containing lipoplex-delivered siRNA were positive for Gal-9 but did not recruit G3BP1 (Fig. 2h,i and Supplementary Video 14). Thus, G3BP1 recruitment and condensation is not a generic response to membrane damage but instead depends on the presence of cytosolically exposed mRNA, suggesting that the transcript itself nucleates G3BP1 assembly at rupture sites.

We next investigated whether this response extends beyond transformed cell lines. Primary normal human keratinocytes (NHEKs) were electroporated with MCP-Halo and, 48 h later, transfected with mRNA lipoplexes before immunostaining for G3BP1. To account for potential donor-dependent variability, we examined both cells from individual donors and pooled cells from different donors. In both preparations, G3BP1 was recruited to sites of cytosolic mRNA exposure, recapitulating the observations in U2OS cells (Fig. 2j,k).

To further resolve the spatial relationship between Gal-9, G3BP1 and exposed mRNA, we performed high-resolution time-lapse imaging of U2OS cells expressing Gal-9 and MCP, electroporated with G3BP1 and, after 48 hours, transfected with mRNA lipoplexes. Gal-9 occupied a region adjacent to, but distinct from, the exposed mRNA signal, whereas G3BP1 colocalized with the mRNA (Extended Data Fig. 3a). We also examined the relationship between G3BP1 and ALIX, which has been implicated in condensate formation at chemically damaged lysosomes^26^. Although G3BP1 accumulated at damage sites in cells co-stained for ALIX and G3BP1, the two proteins did not colocalize (Extended Data Fig. 3c). Consistent with this distinction, live-cell imaging of a stable cell line co-expressing mEGFP-ALIX and MCP-Halo revealed no significant ALIX recruitment to sites of cytosolic mRNA exposure (Extended Data Fig. 3d). Furthermore, neither calcium chelation with BAPTA-AM (Extended Data Fig. 3e) nor siRNA-mediated knockdown of ALIX prevented G3BP1 assembly at rupture sites or enhanced mRNA expression following delivery by LNPs or lipoplexes (Extended Data Fig. 3f,g). We also detected no significant recruitment of the ESCRT-III-associated protein IST1 to Gal-9 positive sites of mRNA exposure (Extended Data Fig. 3h). Collectively, these findings identify a localized, mRNA-dependent G3BP1 response to endosomal rupture that is mechanistically distinct from the previously described ESCRT-III associated condensates at damaged lysosomes^26^.

### G3BP1 assemblies restrain translation of cytosolically exposed mRNA

Recruitment of G3BP1 to sites of endosomal rupture raises the question of whether this response has functional consequences for the translation of delivered mRNA. To address this, we electroporated mScarlet–G3BP1 into U2OS cells stably expressing mEGFP–Gal-9 and ScFv-Halo and, 36-48 h later, transfected the cells with mRNA lipoplexes. Time-lapse imaging revealed that G3BP1 disassembly coincided with the onset of translation. Moreover, unmodified mRNA, which exhibited the longest persistence of G3BP1, showed the lowest translation output (Fig. 3a–e and Supplementary Videos 15–17). G3BP1 recruitment occurred with kinetics similar to those of Gal-9, the most rapidly recruited galectin at sites of endosomal damage, placing G3BP1 accumulation at the earliest stages of cytosolic exposure (Fig. 3f).

**Fig. 3.**
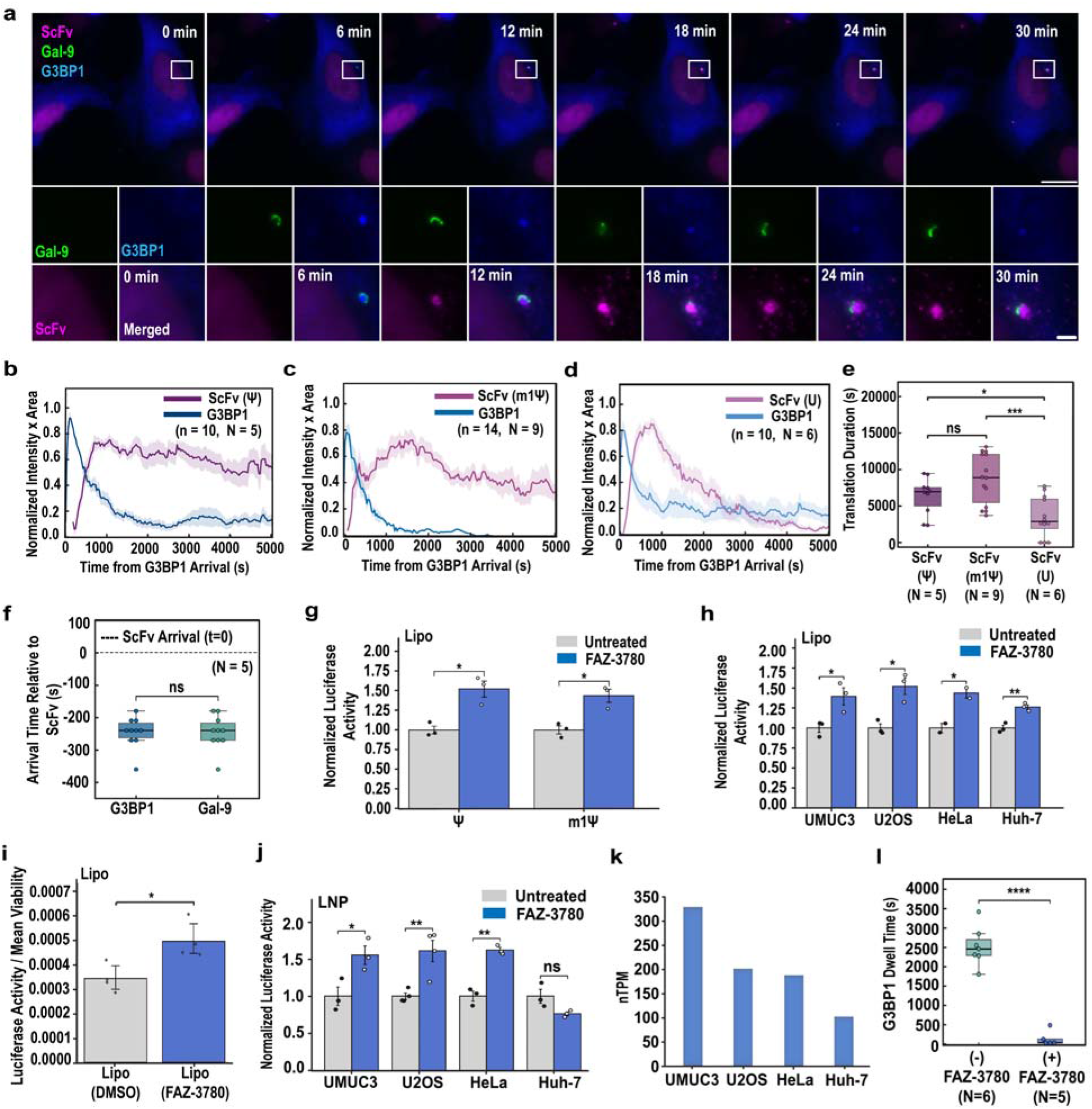
G3BP1 persistence limits translation of delivered mRNA. **a,** Live-cell imaging of U2OS cells expressing mEGFP–Gal-9, mScarlet–G3BP1 and ScFv–Halo after reporter-mRNA delivery. Gal-9 and G3BP1 accumulate before detectable translation, and ScFv signal increases as G3BP1 disperses. Boxed regions are magnified below. **b – d,** Normalized G3BP1 and ScFv integrated intensities for Ψ-modified (b), m1Ψ-modified (c), and unmodified (d) reporter mRNA. Only translating events are included for unmodified mRNA. Ψ: 10 events from 5 cells; m1Ψ: 14 events from 9 cells; unmodified: 10 events from 6 cells. **e,** Duration of localized translation for the mRNA conditions in b–d. Dots represent individual events; two-sided Welch’s t-tests were performed without correction for multiple comparisons. **f,** Gal-9 and G3BP1 arrival times relative to the first detectable ScFv signal (t = 0) after delivery of Ψ-modified reporter mRNA. A two-sided paired t-test compares Gal-9 and G3BP1 arrival times. **g,** Reporter expression after G3BP1/2 inhibition with 12 µM FAZ-3780 following lipoplex-mediated delivery of Ψ-modified or m1Ψ-modified mRNA. (n=3 biological replicates). **h,** Effect of 12 µM FAZ-3780 on expression of lipoplex-delivered Ψ-modified mRNA in the indicated cell lines (n=3 biological replicates for U2OS, UMUC3, Huh-7 cells and n=2 for HeLa cells). **i,** Normalized luciferace expression normalized to cell viability in pooled-donor primary NHEKs after Ψ-modified mRNA delivery with lipoplexes (Lipo) and 25 µM FAZ-3780 treatment. (n=4 biological replicates). **j,** Effect of 50 µM FAZ-3780 on expression of LNP-delivered Ψ-modified mRNA in the indicated cell lines (n=3 biological replicates). **k,** G3BP1 mRNA abundance levels for the tested cell lines based on the Human Protein Atlas database reported as normalized transcripts per million (nTPM). **l,** G3BP1 residence times at cytosolic mRNA-exposure sites in U2OS cells treated with or without FAZ-3780 after Ψ-modified mRNA delivery. The experiment was done twice. Two-sided unpaired Welch’s t-test. Scale bars, 20 µm (a, overview) and 2 µm (a, magnified views). Box plots show medians, interquartile ranges and whiskers extending to the most extreme values within 1.5 times the interquartile range; dots represent individual events. N denotes the number of analyzed cells and n the number of analyzed events. For each reported n value, events were analyzed across at least three biological replicates unless otherwise specified. ns, not significant (P > 0.05); *P ≤ 0.05; **P ≤ 0.01; ***P ≤ 0.001; ****P ≤ 0.0001.

To test directly whether G3BP1 activity limits expression from delivered mRNA, we treated cells with 6.25-50 µM FAZ-3780, a small-molecule inhibitor of stress-granule formation that targets the NTF2-like protein-interaction pocket of G3BP1/2^40^. FAZ-3780 increased protein expression from lipoplex-delivered mRNA by approximately 40%. This effect was observed for both Ψ- and m1Ψ-modified mRNAs across several cell lines, although its magnitude varied with cell type (Fig. 3g,h). To determine whether this effect extended beyond transformed cell lines, we also treated primary NHEK cells with FAZ-3780. After normalizing expression to cell viability, we observed a comparable increase in mRNA expression (Fig. 3i).

Because the small size of LNPs (approximately 76 nm) and their low mRNA cargo precluded reliable resolution of G3BP1 recruitment at individual LNP-associated membrane rupture sites, we assessed the functional effect of G3BP1 inhibition using bulk luciferase assays. FAZ-3780 increased luciferase expression from LNP-delivered mRNA by 50–65% across several cell types (Fig. 3j). The magnitude of this response was again cell-type dependent. Notably, Huh-7 cells, which express relatively little G3BP1 (Fig. 3k)^41,42^ and exhibit high mRNA/LNP uptake^13^, showed no improvement in expression following FAZ-3780 treatment. This result is consistent with the inhibitor having a limited effect in cells with relatively lower G3BP1 for recruitment to exposed mRNA. Time-lapse imaging further showed that FAZ-3780 significantly shortened G3BP1 residence at rupture sites without preventing its initial recruitment (Fig. 3l). We did not pursue genetic depletion of G3BP1/2, because their knockdown has been reported to compromise cell viability following endolysosomal damage^26^, potentially confounding measurement of mRNA expression. Together, these findings support a role for G3BP1 in restricting translation from cytosolically exposed mRNA, with pharmacological disruption of G3BP1-dependent assembly enhancing protein output following both lipoplex and LNP delivery.

### FUS is recruited to sites of endosomal rupture and promotes mRNA translation

FUS, TDP-43 and HuR have been reported to associate with condensates formed in response to RNA virus infection^43^, making them candidate components of the assemblies that form around cytosolically exposed mRNA. We therefore examined their recruitment following mRNA delivery. Time-lapse imaging of U2OS cells overexpressing mEGFP-tagged TDP-43 or HuR revealed no significant accumulation of either protein to sites of Ψ-modified mRNA cytosolic exposure following lipoplex delivery (Extended Data Fig. 4a,b).

In contrast, FUS was recruited to sites of mRNA exposure following lipoplex delivery, both after electroporation into HeLa cells and in U2OS cells stably overexpressing FUS–mEGFP (Fig. 4a,b and Supplementary Videos 18–21). This recruitment occurred irrespective of mRNA modification. Kinetic analysis showed that FUS accumulated shortly after Gal-9 recruitment for all three mRNA preparations, but its subsequent disassembly was faster from unmodified mRNA than from Ψ- and m1Ψ-modified mRNA, for which the kinetics were comparable (Fig. 4b,c, Extended Data Fig. 5a–f). Thus, nucleotide modification has contrasting effects on the persistence of the two proteins: it shortened G3BP1 residence while prolonging FUS association with exposed mRNA. The timing of FUS and G3BP1 recruitment relative to MCP was similar, consistent with both proteins being recruited immediately following cytosolic exposure of the mRNA (Extended Data Fig. 5i).

**Fig. 4.**
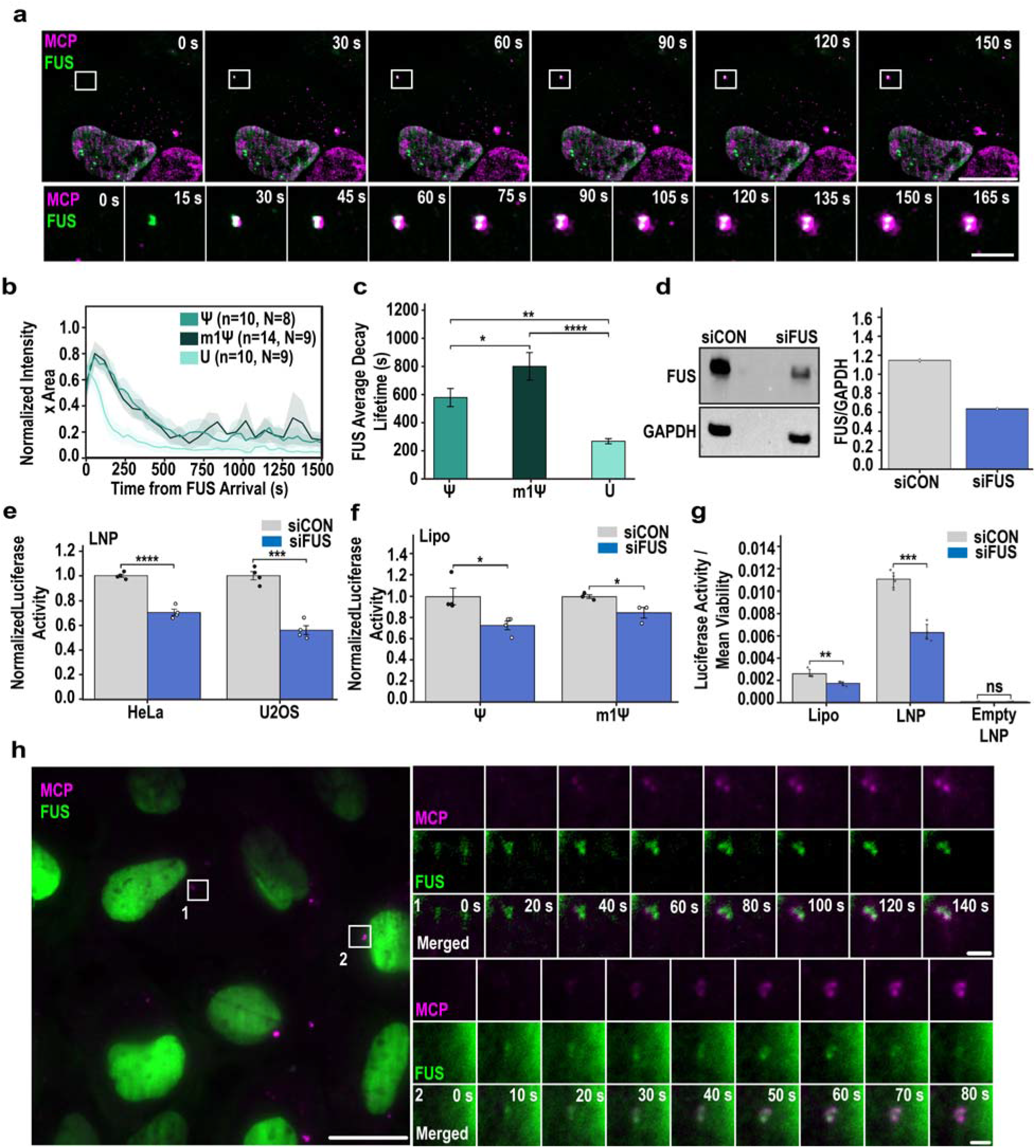
FUS is recruited to cytosolically exposed mRNA and promotes its expression. **a,** Super-resolution live-cell imaging of HeLa cells expressing EGFP–FUS and MCP–Halo, showing transient FUS accumulation at cytosolic mRNA-exposure sites. Boxed regions are magnified below. **b,** Mean background-subtracted FUS integrated intensity, normalized to the maximum of each event, for the indicated mRNA modifications. Shading indicates s.e.m. across events. **c,** Amplitude-weighted average FUS lifetimes from double-exponential fits to the mean normalized decay profiles. Error bars are approximate propagated standard errors, assuming uncorrelated fitted parameters. Approximate two-sided Wald tests with Holm correction were used for three pairwise comparisons. Ψ: 10 events from 8 cells; m1Ψ: 14 events from 9 cells; unmodified: 10 events from 9 cells. **d,** Representative immunoblot and densitometric quantification of FUS depletion by siRNA, with GAPDH as the loading control. **e,** Effect of FUS depletion on expression of LNP-delivered Ψ-modified mRNA in HeLa and U2OS cells (n=4 biological replicates). **f,** Effect of FUS depletion on expression of Ψ-modified and m1Ψ-modified mRNA delivered with lipoplex in U2OS cells (n=3 biological replicates). **g,** Relative luciferace expression normalized to cell viability following Ψ-modified mRNA delivery by lipoplex (Lipo) or LNPs, with empty LNPs as the negative indicated control (n=3 biological replicates). **h,** Live-cell imaging of U2OS cells expressing MCP–Halo and endogenously tagged msfGFP–FUS generated by CRISPR–Cas9-mediated knock-in. Boxed regions 1 and 2 are magnified on the right. Scale bars: 10 and 20 µm (a and h overviews, respectively) and 2 µm (a, h, magnified views). Other comparisons use two-sided unpaired Student’s t-tests; error bars indicate s.e.m. unless otherwise specified. N denotes the number of analyzed cells and n the number of analyzed events. For each reported n value, events were analyzed across at least three biological replicates unless specified otherwise. ns, not significant (P > 0.05); *P ≤ 0.05; **P ≤ 0.01; ***P ≤ 0.001; ****P ≤ 0.0001. Significance in c refers to Holm-adjusted P values.

Given that FUS depletion has been reported to increase cellular permissiveness to enterovirus infection^43^, we initially hypothesized that FUS knockdown would similarly enhance expression from delivered mRNA. Instead. siRNA-mediated knockdown of FUS reduced expression from both LNP- and lipoplex-delivered mRNA by up to two-fold in U2OS and HeLa cells, including for m1Ψ -modified mRNA (Fig. 4d–f). Cell-viability measurements showed no reduction relative to cells treated with control siRNA, indicating that the decreased expression was not attributable to loss of cell number (Fig. 4g). Furthermore, independent siRNA sequences reduced expression in proportion to their respective knockdown efficiencies, supporting an on-target effect rather than an off-target activity of an individual siRNA (Extended Data Fig. 5j,k). These results indicate that FUS has a distinct role in the cellular response to delivered mRNA, promoting its expression rather than restricting it as reported in the context of enterovirus infection.

To exclude the possibility that FUS recruitment resulted from overexpression, we generated U2OS cells expressing endogenously tagged FUS–msfGFP by CRISPR knock-in and co-expressing MCP-Halo (Extended Data Fig. 5l,m). Following transfection with mRNA-containing lipoplexes, FUS recruitment was less pronounced than in cells overexpressing FUS but remained detectable at sites of cytosolic mRNA exposure by both confocal and HiLo time-lapse imaging (Fig. 4h, Extended Data Fig. 5n and Supplementary Video 22). Recruitment was also observed for a 1.2-kb mRNA encoding Renilla luciferase and lacking the MS2 array (Extended Data Fig. 5o), as well as for the dCas9–Fok1 mRNA lacking a 3′ UTR (Extended Data Fig. 5p). Thus, FUS recruitment does not depend on transcript length, the MS2 array or a particular sequence.

The positive contribution of FUS to expression from delivered mRNA is consistent with its prolonged association with Ψ- and m1Ψ-modified transcripts relative to unmodified dsRNA-contaminated mRNA. It is also in line with previous observations of FUS in mRNA-containing extracellular granules and extracellular vesicles, as well as its requirement for localized translation of selected endogenous mRNAs^44–46^. Together, these findings identify FUS as a factor recruited to sites of endosomal rupture that supports expression from delivered mRNA. The molecular mechanism by which FUS promotes translation in this context remains to be determined.

## Discussion

Endosomal escape is commonly viewed as a discrete event in which membrane disruption releases cargo that subsequently diffuses into the cytosol. Our findings challenge this simplified view by showing that cytosolic exposure of mRNA, although necessary, is insufficient for productive translation. Instead, RNA-binding proteins accumulate at sites of endosomal rupture during the interval between membrane damage and detectable protein synthesis, and functional perturbations of these proteins alter expression from delivered mRNA. Together, these observations support a model in which RNA–protein assembly at the site of cytosolic exposure constitutes an additional regulatory step in mRNA delivery, influencing whether exposed transcripts become productively translated or not.

A substantial fraction of lipoplex-delivered mRNA remained associated with rupture sites after cytosolic exposure, yet could support translation at these locations. This observation is consistent with models in which mRNA emerges from damaged endosomes as part of a lipid–mRNA complex rather than as freely diffusing RNA^11,47^, and with reports that stronger interactions between ionizable lipids and mRNA can enhance delivery efficiency^48^. However, Gal-9 colocalizes with lipoplexes, whereas most exposed mRNA occupied an adjacent but spatially distinct region, suggesting that the retention of mRNA at rupture sites does not simply reflect continued association with the delivery vehicle (Extended Data Fig. 1f and Extended Data Fig. 3a). Thus, endosomal rupture may create a localized cytosolic environment in which exposed mRNA remains spatially confined and accessible to cellular factors.

Within this post-rupture environment, G3BP1 acts as a negative regulator of mRNA expression. It is recruited with kinetics similar to those of Gal-9, and its persistence at rupture sites correlates inversely with translation. Moreover, pharmacological inhibition of G3BP1/2 assembly with FAZ-3780 increases protein output from both lipoplex- and LNP-delivered mRNA. These findings suggest that G3BP1-dependent assembly can restrict the productive use of cytosolically exposed transcripts, potentially by retaining them in a translationally repressed state. FAZ-3780 nevertheless has limited cellular potency, typically requiring concentrations of 20–50 µM, and its in vivo pharmacology, safety and efficacy data remain unestablished^49^. More potent inhibitors, or protein domains or peptides that mimic the competitive interactions through which alphavirus capsid proteins inhibit G3BP1 condensation^50^, could be co-formulated with mRNA and provide alternative means of modulating this response. Such approaches might increase protein output without requiring more extensive endosomal disruption, which can itself promote cytotoxicity and inflammation^17^.

FUS appears to have an opposing, pro-expression role. Its depletion reduces expression from delivered mRNA without compromising cell viability, and endogenous tagging confirmed its recruitment to rupture sites at physiological expression levels. These findings suggest that FUS promotes the productive expression of cytosolically exposed transcripts, potentially by facilitating their localized translation, as previously reported for mRNAs associated with the tumor-suppressor protein APC^44^. Thus, enhancing FUS recruitment or activity at sites of mRNA exposure may therefore offer a complementary strategy for improving mRNA delivery. Notably, mRNA incorporated into preformed FUS condensates in vitro showed neither detectable cellular uptake nor endosomal escape (data not shown), consistent with FUS acting downstream of cellular uptake and cytosolic exposure rather than facilitating these preceding steps. We note that the molecular basis of FUS-mediated enhancement of mRNA expression remains to be determined, but may involve effects on transcript stability, translation initiation, or the organization of localized translation machinery.

The contrasting responses of G3BP1 and FUS to nucleoside modification point to an additional layer of competitive regulation. Ψ substitution has recently been shown to be sufficient to promote the selection of RNAs for extracellular transport between cells^22^. Here, we find that Ψ and m1Ψ shorten G3BP1 persistence while prolonging FUS persistence at sites of cytosolic mRNA exposure, relative to unmodified mRNA preparations containing immunostimulatory dsRNA (Fig. 5). These differences suggest that the chemical composition of delivered RNA influences the identity and relative persistence of the proteins recruited to it. We therefore propose that, alongside the previously described role of protein condensates in plugging and stabilizing damaged lysosomes^24,25^, RNA–protein assemblies at ruptured endosomes constitute a rapid surveillance response whose composition and persistence are dynamically shaped by the molecular features of incoming transcripts. In this model, modified mRNA is recognized as “self”, favoring a local environment with reduced stress-granule scaffold protein G3BP1 and sustained translation-promoting protein FUS, thereby promoting productive local translation. Conversely, unmodified and dsRNA-containing mRNA sustains G3BP1 accumulation and is translated less efficiently, potentially reflecting differences in RNA recognition, innate immune signaling, or both. Distinguishing direct recognition of RNA chemistry from responses to dsRNA or other immunostimulatory features, and defining how FUS supports mRNA expression, will require determining the molecular composition and recruitment hierarchy of these assemblies.

**Fig. 5.**
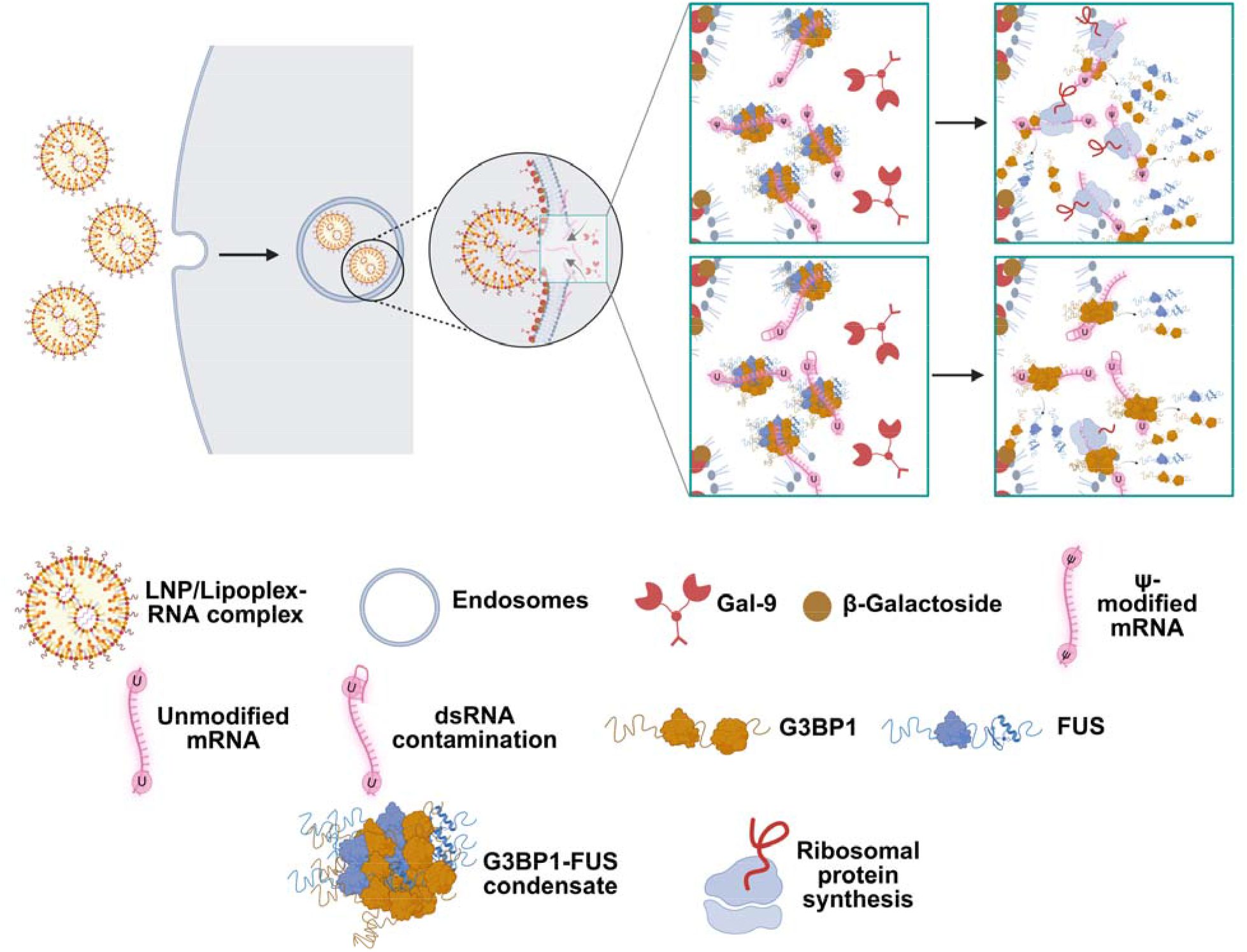
Nucleoside modifications and dsRNA content differentially affect G3BP1 and FUS persistence at sites of cytosolic mRNA exposure. Pseudouridine (Ψ) and N¹-methylpseudouridine (m¹Ψ) substitution shorten G3BP1 persistence while prolonging FUS persistence at sites of cytosolic mRNA exposure, compared with unmodified mRNA preparations containing immunostimulatory double-stranded RNA (dsRNA). These contrasting responses suggest that nucleoside modification contributes to the differential regulation of G3BP1 and FUS interactions with cytosolic mRNA.

More broadly, the imaging platform developed here simultaneously visualizes membrane damage, cytosolic mRNA exposure, protein recruitment, and mRNA translation in living cells. It therefore provides a means to evaluate delivery formulations beyond their ability to induce endosomal disruption, by directly assessing whether cytosolically exposed cargo downstream remains available for productive expression. In particular, it may help distinguish formulations that achieve membrane damage as monitored by Gal-9 recruitment from those that support efficient translation while avoiding excessive endosomal injury. Together, our findings identify the site of endosomal rupture as an active regulatory environment in which RNA–protein recruitment is associated with distinct expression outcomes, and establish post-rupture RNA–protein assembly as a potential target for improving mRNA delivery efficiency.

## Methods

### Plasmid construction

Plasmids were generated using In-Fusion Snap Assembly Master Mix (Takara Bio, 638947) with PCR-amplified inserts bearing 15-bp terminal overlaps and restriction enzyme linearized vectors. Assembly reactions were incubated at 50 °C for 15 min according to the manufacturer’s instructions. We transformed MS2-array-containing plasmids into NEB Stable competent cells (New England Biolabs; Fisher Scientific, NC0768018), whereas we transformed other constructs into Stellar competent cells (Takara Bio, 636763). We screened individual colonies by nanopore sequencing and selected sequence-verified clones. A segmented 120-bp poly(A)-encoding sequence was assembled from synthetic DNA fragments and inserted by restriction–ligation cloning.

### In vitro transcription and fluorescent labeling of dCas9–Fok1 mRNA

mRNA was synthesized from 1 µg EcoRI-HF-linearized DNA template (New England Biolabs, R3101S) using the HiScribe T7 mRNA Kit with CleanCap Reagent AG (New England Biolabs, E2080; Fisher Scientific, 50-217-2596). The Ψ-modified dCas9–Fok1 mRNA was fully pseudouridine-substituted. Reactions were performed in a final volume of 20 µl for 3 h at 37 °C to generate Cap 1-capped transcripts. mRNA was purified using the MEGAclear Transcription Clean-Up Kit (Thermo Fisher Scientific, AM1908) and eluted in 100 µl nuclease-free water.

Purified mRNA was sequentially azido-modified and polyadenylated using yeast poly(A) polymerase (Thermo Fisher Scientific, 74225Z25KU), with 2′-azido-2′-deoxyadenosine-5′-triphosphate (Jena Bioscience, NU-976S) or ATP, respectively. Each reaction was incubated at 37 °C for 30 min and followed by MEGAclear purification. mRNA was labeled with Click-iT Alexa Fluor 647 sDIBO Alkyne (Thermo Fisher Scientific, C20022) for 30 min at room temperature and purified using MEGAclear kit. RNA concentration and Alexa Fluor 647 absorbance at 650 nm were measured using a NanoDrop spectrophotometer (Thermo Fisher Scientific).

### SunTag–Rluc–MS2 reported mRNA synthesis

Plasmid DNA was linearized overnight using MluI-HF (New England Biolabs, R3198S) and purified using a DNA clean-up kit (Zymo Research, D4033). Linearized templates contained a T7 promoter followed by the 5′-AG initiation sequence required for CleanCap AG. mRNAs containing uridine, pseudouridine, or N1-methylpseudouridine were synthesized using HiScribe T7 mRNA Kit or CleaScript T7 RNA polymerase (ARCEGEN; Fisher Scientific, NC3444871) and co-transcriptionally capped using CleanCap Reagent AG (TriLink Biotechnologies, N-7113).

Each 20-µl reaction contained 1 µg linearized DNA template, 1× transcription buffer, 5 mM each ATP, CTP and GTP, 5 mM UTP, pseudouridine-5’-triphosphate (TriLink Biotechnologies, N-1019-1) or N1-methylpseudouridine-5’-triphosphate (TriLink Biotechnologies, N-1081-1), 4 mM CleanCap AG, 0.04 U inorganic pyrophosphatase and 250 U T7 RNA polymerase. Reactions were mixed by gentle inversion and incubated at 37 °C for 2 h. DNA templates were digested using RNase-free DNase I (NEB, M0303S) at 37 °C for 15 min, and mRNA was purified as described above. RNA concentration and purity were measured using a NanoDrop spectrophotometer, and integrity was assessed by electrophoresis on a 1% MOPS–formaldehyde denaturing agarose gel.

### DNA electroporation

DNA electroporation was performed using a Neon NxT system (Thermo Fisher Scientific) with 100-µl tips. Each reaction contained 0.5–1×10 cells and 5–10 µg DNA. U2OS cells received four 10-ms pulses at 1,230 V, whereas HeLa cells received two 35-ms pulses at 1,005 V, following the manufacturer’s recommended DNA-transfection conditions.

### Generation of stable reporter cell populations

Stable cell populations expressing MCP–Halo, mEGFP–Gal9, MCP–Halo/scFv–sfGFP, MCP–Halo/mEGFP–Gal9, mEGFP–Gal9/scFv–Halo or mEGFP–ALIX/MCP–Halo were generated using an AAVS1-targeted knock-in strategy. Reporter and AAVS1 zinc-finger nuclease plasmids (Addgene, 89707) were introduced at a reporter-to-nuclease ratio of 1:9 using the Neon NxT system, as described in ‘DNA electroporation’. Cells were plated in 12-well plates at 2 × 10 cells per well. Puromycin selection (1 µg ml⁻¹; Thermo Scientific Chemicals, J61278.MB) began 48 h after electroporation and continued for 7 days. Double-reporter populations were concurrently selected with 150 µg ml⁻¹ hygromycin B (Corning; Fisher Scientific, MT30240CR), beginning 48 h after electroporation and continuing for 7 days. Reporter-expression pools were isolated by fluorescence-activated cell sorting (FACS) using a Bigfoot Cell Sorter with a Biosafety Cabinet (ThermoFisher) and passaged for 1 month to ensure stable expression.

### Generation of cell line with endogenous FUS tagged with msfGFP

U2OS–MCP cells were electroporated with pX458_mCherry-FUS-gRNA (Addgene, 237685) and the promoterless donor pUC19_msfGFP-FUS-repair-template (Addgene, 237684), using a donor:Cas9/guide RNA plasmid ratio of 1:3 under the conditions described in above. The donor was designed to introduce an N-terminal msfGFP tag at the FUS locus. GFP-positive cells were isolated 7 days after electroporation by fluorescence-activated cell sorting and cultured for one month to assess stable GFP expression.

### Generation of ALIX, IST1, and FUS overexpressing stable reporter cell lines

ALIX-H30-GFP U2OS cells were created by transfecting U2OS cells with an ALIX-H30-GFP expressing plasmid followed by G418 sulfate (Corning, 30-234-CR) selection at 0.5 mg/ml^51^. IST1-GFP U2OS cells were generated as previously described^52^. U2OS cells overexpressing FUS were generated by electroporating FUS-GFP plasmid (Addgene, 60362) and selected with G418 antibiotic (Thermo Fisher, 10131035) for 7 days, followed by FACS sorting. MCP-Halo was then incorporated into the AAVS1 locus of ALIX, and FUS-overexpressing cells, as described previously, followed by puromycin selection and FACS sorting.

### mRNA transfection using Lipofectamine MessengerMAX

Cells were seeded in 35-mm glass-bottom dishes at 70–90% confluence and transfected 24–48 h later. Each transfection used 2.5 µg mRNA and 7.5 µl Lipofectamine MessengerMAX (Thermo Fisher Scientific, LMRNA003), prepared according to the manufacturer’s instructions.

### Live-cell imaging

Live-cell imaging was performed at 37 °C in phenol-red-free Leibovitz’s L-15 medium (Fisher Scientific, 21083027) supplemented with 10% fetal bovine serum (Gibco; Fisher Scientific, A5670401).

Simultaneous dual-color imaging was performed on an ONI Nanoimager with a 100×/1.45-NA oil-immersion objective in highly inclined and laminated optical microscopy (HILO) or digital-micromirror-device (DMD)-based confocal mode. For HILO imaging, the excitation angle was 52°. Excitation was at 473 nm with an 8% laser-power setting (approximately 2 mW) and at 640 nm with a 5% laser-power setting. Emission was collected through a dual-band filter with passbands of 498–524 and 550–620 nm and a single-band filter with a passband of 665–705 nm. A 640-nm long-pass dichroic separated the detection channels. Images were acquired with an sCMOS camera using NimOS, 100-ms exposures per channel and a sample-plane pixel size of 117 nm. HILO time-lapse movies were acquired at 100ms per frame for 50 s. Confocal images were acquired in DMD-based line-scanning mode. Channels were registered using a bead map and custom code.

Object-based colocalization analysis of ONI Nanoimager images was performed using ComDet v0.5.6 in Fiji. Fluorescent puncta were detected independently in each channel, and colocalization was defined using a maximum center-to-center distance of 2 pixels, corresponding to 234 nm at a sample-plane pixel size of 117 nm.

Additional HILO imaging was performed on an Olympus IX83 microscope equipped with a 100×/1.5-NA oil-immersion objective (Olympus UPlanApo), an Abbelight SAFe360 fiber-coupled illuminator and a Hamamatsu ORCA-Fusion 4.0 sCMOS camera. Temperature was maintained at 37 °C using an objective heater (Bioptechs) and a stage-top incubator (Tokai Hit). Samples were excited at 488, 561, and 647 nm, with laser powers of 12%, 5%, and 1%, respectively. Images were acquired using Abbelight NEO Live Imaging software in HILO mode over a 1240 × 1240 pixel region of interest, corresponding to approximately 124 µm × 124 µm in the sample plane, with 100-ms exposures per frame. Frame intervals were 30–60 s and acquisition durations were 1–8 h.

Optical-sectioning imaging was performed on a ZEISS Lattice SIM 5 in SIM Apotome mode, with a 63×/1.40-NA oil-immersion objective and a Hamamatsu ORCA-Fusion BT back-thinned sCMOS detector. Excitation wavelengths were 405, 488, 561 and 640 nm. Z-stacks of three optical sections spaced 1 µm apart were acquired at 15-s intervals, with 5 ms exposures per phase/channel and a sample-plane pixel size of 63 nm. Images were acquired and processed in ZEISS ZEN Blue using SIM Apotome, and z-stacks were maximum-intensity projected.

Correlative optical diffraction tomography and epifluorescence imaging were performed using a 3D Cell Explorer-fluo (Nanolive) with a 60×/0.8-NA air objective and a CMOS camera incorporating a Sony IMX174 sensor. Three-dimensional refractive-index tomograms were acquired using 520-nm laser illumination. Two-dimensional fluorescence images were acquired using the integrated CoolLED illumination system with FITC and Cy5 filter sets (474 and 635 nm, respectively) and 100-ms exposures. Time-lapse images were acquired at 30–60-s intervals for 1-3 h. Acquisition and tomographic reconstruction used STEVE software (Nanolive).

### Calcium chelation

U2OS cells expressing MCP–Halo were electroporated with mEGFP–G3BP1 and plated in 35-mm dishes as described above. At 48 h after electroporation, cells were treated with 15 µM BAPTA-AM (Cayman Chemical, 15551) for 1 h, washed three times with phosphate-buffered saline (PBS) lacking calcium and magnesium (Thermo Fisher, 10010023), and transfected with Ψ-modified mRNA using Lipofectamine MessengerMAX. Cells were imaged on the Abbelight SAFe system at 1-min per frame as described above.

### Fixation and immunostaining

U2OS cells expressing MCP–Halo or mEGFP–Gal9 were plated in collagen-coated 35-mm glass-bottom dishes at 70–90% confluence and transfected with mRNA using Lipofectamine. At 2–4 h after transfection, cells were washed three times with phosphate-buffered saline (PBS) and fixed in 4% paraformaldehyde in PBS for 10 min at room temperature. Following three washes with PBS, cells were permeabilized with 0.1% Triton X-100 in PBS for 15 min at room temperature, washed three times with PBS, and blocked with 3% bovine serum albumin (BSA) in PBS for 1 h at room temperature.

Primary antibodies were diluted in 3% BSA in PBS and incubated with the cells for 3 h at room temperature. G3BP1 was detected using a directly conjugated CoraLite 555 anti-G3BP1 monoclonal antibody (Proteintech, CL555-66486; 1:1,000). ALIX was detected using a rabbit monoclonal anti-ALIX antibody (Abcam, ab275377; 1:1,000). Following primary-antibody incubation, cells were washed three times with PBS. For detection of the rabbit primary antibody, cells were incubated for 1 h at room temperature with Alexa Fluor 647-conjugated, highly cross-adsorbed goat anti-rabbit immunoglobulin G (IgG; heavy and light chains) secondary antibody (Thermo Fisher Scientific, A-21245; 1:1,000) diluted in 3% BSA in PBS. Cells were washed three times with PBS and maintained in PBS before imaging. Antibody incubations and subsequent washing steps were performed protected from light.

The same fixation, permeabilization, blocking, and antibody-incubation conditions were used across experiments.

### siRNA knockdown, luciferase activity, and cell viability

Cells were seeded at 8,000 cells per well in 96-well plates on day 0. On day 1, cells were transfected with 1 pmol siRNA per well using 0.3 µl Lipofectamine RNAiMAX (Thermo Fisher Scientific, 13778030), according to the manufacturer’s instructions. FUS-targeting siRNA reagents were FUS/TLS siRNA (h) (Santa Cruz Biotechnology, sc-40563), ON-TARGETplus 2.0 Human FUS siRNA-1 (Horizon Discovery, J2-009497-01-0002) and ON-TARGETplus 2.0 Human FUS siRNA-2 (Horizon Discovery, J2-009497-02-0002). The negative-control siRNA was Silencer Select Negative Control No. 1 siRNA (Invitrogen; Fisher Scientific, 43-908-43). For ALIX depletion, cells were transfected with ALIX-targeting siRNA (Thermo Fisher; 5′-CCUGGAUAAUGAUGAAGGA-3′). The medium was replaced on day 2 and incubated to recover for 24 h. On day 3, cells were treated with 1 µM Shield-1 (Cayman Chemical, 37325) for 1 h before mRNA delivery. Cells received either LNP-encapsulated mRNA at a final mRNA concentration of 0.75 µg ml⁻¹ or 100 ng mRNA per well formulated with 0.3 µl Lipofectamine MessengerMAX, prepared according to the manufacturer’s instructions. At 22–24 h after mRNA delivery, Renilla luciferase activity was measured using the Renilla-Glo Luciferase Assay System (Promega, E2710), and cell viability was assessed using the CellTiter-Glo Luminescent Cell Viability Assay (Promega, G7570), according to the manufacturers’ instructions.

### siRNA knockdown and immunoblotting

For FUS depletion, cells were plated in 24 well dishes at 80-90% confluency overnight. On the next day cells were transfected with FUS/TLS siRNA (Santa Cruz Biotechnology, sc-40563), ON-TARGETplus 2.0 Human FUS siRNA-1 (Horizon Discovery, J2-009497-01-0002), or ON-TARGETplus 2.0 Human FUS siRNA-2 (Horizon Discovery, J2-009497-02-0002), as described above. For ALIX depletion, cells were transfected with ALIX-targeting siRNA (Thermo Fisher, 5′-CCUGGAUAAUGAUGAAGGA-3′) and incubated over night. The following day media was changed and cells were incubated for an additional 24 h. Knockdown efficiency was assessed by western blotting.

Cells were washed with ice-cold phosphate-buffered saline (PBS) and lysed in radioimmunoprecipitation assay (RIPA) buffer freshly supplemented with 1× EDTA-free Protease Inhibitor Cocktail (MedChemExpress, HY-K0010), 1× Phosphatase Inhibitor Cocktail I (MedChemExpress, HY-K0021), and 1 mM phenylmethylsulfonyl fluoride (PMSF). Lysates were incubated on ice for 30 min with brief vortexing every 10 min and clarified by centrifugation at 14,000 × g for 20 min at 4 °C. Clarified supernatants were collected, and equal volumes (14.5 µl) of each lysate were mixed with 5 µl of 4× SDS sample buffer and 0.5 µl of 1 M DTT, yielding a final volume of 20 µl containing 1× SDS sample buffer and 25 mM DTT. Equal volumes were loaded in each lane.

Proteins were separated on 4–12% NuPAGE Bis–Tris gels using MES SDS running buffer at 120 V for approximately 2 h. Proteins were transferred to methanol-activated polyvinylidene fluoride (PVDF) membranes by wet transfer in Tris–glycine buffer containing 20% methanol at a constant current of 100 mA for 60 min at room temperature. Membranes were blocked in LI-COR Intercept Blocking Buffer (LI-COR Biosciences, 927-60003) for 1 h at room temperature with gentle agitation and incubated overnight at 4 °C with primary antibodies diluted in blocking buffer containing 0.2% (v/v) Tween-20.

FUS was detected using rabbit anti-FUS/TLS antibody (Proteintech, 11570-1-AP; 1:5,000), and ALIX was detected using rabbit anti-ALIX antibody (Abcam, clone EPR23653-32, ab275377; 1:1,000). Total PKR was detected using rabbit anti-PKR antibody (Cell Signaling Technology, clone D7F7, 12297T; 1:1,000), and phosphorylated PKR was detected using rabbit anti-phospho-PKR (Thr446) antibody (Invitrogen, clone 2F8, MA5-38282; 1:1,000). GAPDH was detected as a loading control using mouse anti-GAPDH antibody (Proteintech, 60004-1-Ig; 1:10,000).

Membranes were washed three times for 15 min each with Tris-buffered saline containing Tween-20 (TBST). Rabbit primary antibodies were detected using Alexa Fluor 647-conjugated goat anti-rabbit IgG (H+L) secondary antibody (Thermo Fisher Scientific, A-21245; 1:1,000), and GAPDH was detected using IRDye 800CW donkey anti-mouse IgG secondary antibody (LI-COR, 926-32212; 1:10,000). Membranes were incubated with secondary antibodies for 1 h at room temperature protected from light, washed three times with TBST and imaged in the 647-nm and 800-nm channels. Western blot band intensities were quantified by densitometry using ImageJ and a custom macro. Equal-sized rectangular regions of interest were manually positioned around the bands across lanes, and integrated intensities were corrected for local background measured within an equivalent-sized, band-free region of the same lane. Background-corrected target-protein intensities were normalized to the corresponding GAPDH signal in each lane.

### PKR phosphorylation assay

U2OS cells were seeded in 24-well plates one day before treatment and transfected at 80–90% confluence with unmodified, Ψ-modified or m1Ψ-modified mRNA using Lipofectamine MessengerMAX (500 ng mRNA per well) or LNPs (0.75 µg ml⁻¹ mRNA). Poly(I:C) (1 µg ml⁻¹; Fisher Scientific, 50-115-2136), delivered using Lipofectamine RNAiMAX, served as the positive control. Cells were collected 24 h after treatment and processed for immunoblotting as described in ‘siRNA knockdown and immunoblotting’, using anti-phospho-PKR (Thr446; clone 2F8; Invitrogen, MA5-38282) and anti-PKR (clone D7F7; Cell Signaling Technology, 12297T). PKR phosphorylation was reported as the ratio of GAPDH normalized p-PKR to normalized total PKR.

### G3BP1/2 inhibition

Cells were seeded at 16,000 cells per well in 96-well plates on day 0. On day 1, cells were treated with 1 µM Shield-1 and 6.25–50 µM FAZ-3780 (MedChemExpress, HY-162289) for 1 h before mRNA delivery. Cells received either LNP-encapsulated mRNA at a final mRNA concentration of 0.75 µg ml⁻¹ or 100 ng mRNA per well formulated with 0.3 µl Lipofectamine MessengerMAX, prepared according to the manufacturer’s instructions. Renilla luciferase activity was measured 22–24 h later using the Renilla-Glo Luciferase Assay System, according to the manufacturer’s instructions.

### mRNA encapsulation in SM-102 lipid nanoparticles and quality control

mRNA was encapsulated in lipid nanoparticles by Cayman Chemical using a Sunshine microfluidic mixing device fitted with a Sunny 190 XT chip. The total flow rate was 10 ml min⁻¹, and the aqueous-to-organic flow-rate ratio was 3:1. Lipid nanoparticles contained SM-102, DSPC, cholesterol and DMG–PEG(2000) at a molar ratio of 50:10:38.5:1.5, with an N:P ratio of 6:1. Formulations were dialyzed overnight against PBS, pH 7.4, and sucrose was added the following day to a final concentration of 10%.

Particle size and polydispersity index were measured by dynamic light scattering using a Stunner instrument (Unchained Labs). Encapsulated and unencapsulated RNA were quantified using a RiboGreen assay (Thermo Fisher Scientific, R11490).

### dsRNA quantification

Double-stranded RNA (dsRNA) contamination was quantified using the Double-Stranded RNA ELISA Kit (ACROBiosystems, RES-A092), according to the manufacturer’s instructions. mRNA samples were diluted in the supplied sample dilution buffer, and 100 µl of each diluted sample or unmodified 400-bp dsRNA standard was added to the K1 anti-dsRNA antibody-coated plate in three replicate wells. Plates were incubated for 1 h at room temperature with shaking at 400 r.p.m. and washed three times with 300 µl 1× washing buffer per well.

HRP-conjugated J2 anti-dsRNA antibody was added at 0.5 µg ml⁻¹ in a volume of 100 µl per well, followed by incubation for 1 h at room temperature with shaking at 400 r.p.m. Plates were washed three times, and 100 µl substrate solution was added per well. After 20 min at room temperature protected from light, reactions were stopped with 50 µl stop solution per well. Absorbance was measured at 450 nm with a 630-nm reference wavelength within 10 min, using a SpectraMax iD3s instrument (Molecular Devices). dsRNA concentrations were calculated using a four-parameter logistic standard curve, corrected for sample dilution and expressed as pg dsRNA per µg mRNA.

### Primary normal human epidermal keratinocytes (NHEK) experiments

Primary normal human epidermal keratinocytes (NHEKs; MilliporeSigma, C-12003 and C-12006) were cultured in Keratinocyte Growth Medium 2 (MilliporeSigma, C-20011) with the supplied supplement mix and a final CaCl₂ concentration of 0.06 mM. Passage-4 cells (2.5 × 10 per reaction) were electroporated using the Neon NxT system with 100-µl tips. Each 100-µl reaction contained plasmid DNA at 10 µg ml⁻¹ (1 µg per reaction) and received one 40-ms pulse at 1,100 V. Cells were transferred to collagen-coated six-well plates containing prewarmed medium. At 48 h after electroporation, cells were labeled with 40 nM JFX-650 for 1 h. The medium was changed, and cells were washed twice with PBS before SunTag–MS2 mRNA transfection using Lipofectamine MessengerMAX as described above. At 4 h after mRNA delivery, cells were fixed, stained for G3BP1 (Proteintech, CL555-66486) and imaged as described in ‘Fixation and immunostaining’.

#### G3BP1 inhibitor treatment

On day 0, NHEKs were seeded at 16,000 cells per well in 96-well plates containing Keratinocyte Growth Medium 2. Cells were pretreated for 1 h with 1 µM Shield-1 and 6.25–50 µM FAZ-3780 (MedChemExpress, HY-162289), followed by delivery of 100 ng SunTag–MS2 mRNA per well using Lipofectamine MessengerMAX as previously described. Luciferase activity and cell viability were measured 22–24 h later as described above.

### Lipofectamine-coated silica-particle control

Amorphous 3-µm spherical silica particles (Allsphere silica, Alltech Associates, Deerfield, IL, USA) at 10 µg/ml in PBS (Gibco, 10010-023) were coated for 2 hours at room temperature in a 1:1 mixture of particle suspension and Lipofectamine MessengerMax Transfection Reagent, followed by a PBS rinse. The particles were added to serum-free imaging media (FluoroBrite DMEM, A18967-01, Gibco) at an empirical dilution of 5 particles per cell. Particles were allowed to incubate with cells for 2 hours.

Images were acquired on an Olympus IX83 microscope with a Yokogawa CSU-W1 spinning disk confocal scanner unit, an Olympus PlanApo 60x 1.42 NA objective, and a Hamamatsu ORCA-Quest 2 qCMOS digital camera. Colors were imaged as follows: Green, 488 nm laser, 525/50 emission filter, Red, 561 nm laser, 605/52 emission filter. Images were acquired with MetaMorph software with identical laser power and acquisition times in each channel. Version 7.10.3279 (Molecular Devices). Z-stacks were acquired with an acquisition every 200 nanometers.

For analysis in ImageJ, circular ROIs were hand-drawn around the 3 µm particles and converted into lines to measure two-color fluorescence intensity around the perimeter of the particle. The lines were moved to a proximal cytosolic region of the cell not containing beads to measure a local cytosolic intensity. All beads in 24 two-color (transiently and stably transfected) cells were measured at the z-plane where beads had the largest circumference. Plots were created in RStudio with ggplot2.

U2OS cells stably expressing Galectin-9-GFP were transfected with G3BP1-mScarlet using Lipofectamine 2000 and silica particles were added 24 hours post transfection. Cells were imaged in a 2 cm glass-bottom dish with #1.5 cover glass.

### Detection, segmentation, and kinetic analysis of fluorescent puncta

G3BP1 and FUS condensates, mRNA puncta, ScFv-marked translation sites, and Gal-9-positive endosomal damage sites were segmented using ilastik, a machine-learning-based pixel classifier^53^. For each fluorescence channel and experimental condition, representative images were manually annotated as signal or background to train a pixel classifier. The trained classifiers were applied to the corresponding image sequences to generate pixel-wise predictions as previously described^54^. Segmentation masks were exported as HDF5 files using ilastik’s Simple Segmentation model.

The exported masks and corresponding fluorescence images were processed using custom Python code. Individual objects and their boundaries were extracted from the signal class of the segmentation masks. For each segmented object, the background-subtracted integrated fluorescence signal was calculated as the difference between the mean intensity within the object and the mean intensity of all non-object pixels in the corresponding frame, multiplied by the segmented object area. When an event was divided into multiple segmentation fragments within a frame, the background-subtracted integrated signals of all fragments were summed. Each event-level trace was then normalized to its maximum value before kinetic analysis.

Normalized traces were aligned to the first frame of recruitment, defined as t = 0, and plotted as a function of time. Decay kinetics were fitted with either a single-exponential model,

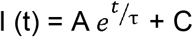

or a bi-exponential model,

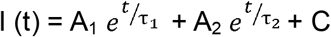

where I (t) is the normalized fluorescence signal at time t; A, A_1_, and A_2_ are the fitted amplitudes; τ, τ_1_, and τ_2_ are the decay lifetimes; and C is the residual offset. The choice between single- and biexponential models was based on the quality of fit and visual inspection of the residuals. For biexponential fits, the fractional contribution of each component was calculated as

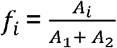

and the amplitude-weighted average decay lifetime was calculated as

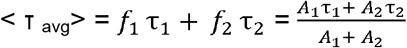

Segmentation accuracy was verified by overlaying the detected boundaries on the corresponding fluorescence images (supplementary video 23).

## Reporting summary

Further information on research design is available in the Nature Portfolio Reporting Summary linked to this article.

## Data availability

All the data that support the findings of this study are available within the article and its Supplementary Information. Source data are available at the Deep Blue Data Repository:

## Code availability

Custom code for analysis of live-cell imaging data is available at GitHub https://github.com/walterlab-um/Endosomal_escape_of_RNAs/tree/main

## Acknowledgment

We thank Guoming Gao for generating U2OS cells overexpressing EGFP-FUS, Mats Ljungman for intellectual and funding acquisition support, members of the University of Michigan flow cytometry core for providing training and instruments for cell sorting, and the Biointerfaces Institute for access to, and training on, the correlative ODT microscope.

## Author contribution

Conceptualization: A.A., B.H., N.G.W. Methodology: A.A., B.H., K.P.B., N.G.W., P.I.H. Data analysis and curation: A.A., B.H., K.P.B. Investigation: A.A., B.H. Writing and editing: A.A., B.H., K.P.B., N.G.W., P.I.H. Supervision: N.G.W., P.I.H. Funding acquisition: N.G.W.

## Funding

N.G.W. acknowledges funding from NIH grants R35 GM131922 and R01 CA285730.

## Competing interests

A.A. and N.G.W. are co-inventors of US provisional patent application no. 64/186,177 covering composition and methods for improving the expression of delivered mRNA based on findings described in this paper. The patent was filed through and managed by the Office of University of Michigan Technology Ventures. The other authors declare no competing interests.

---

**Extended Data Fig. 1.**
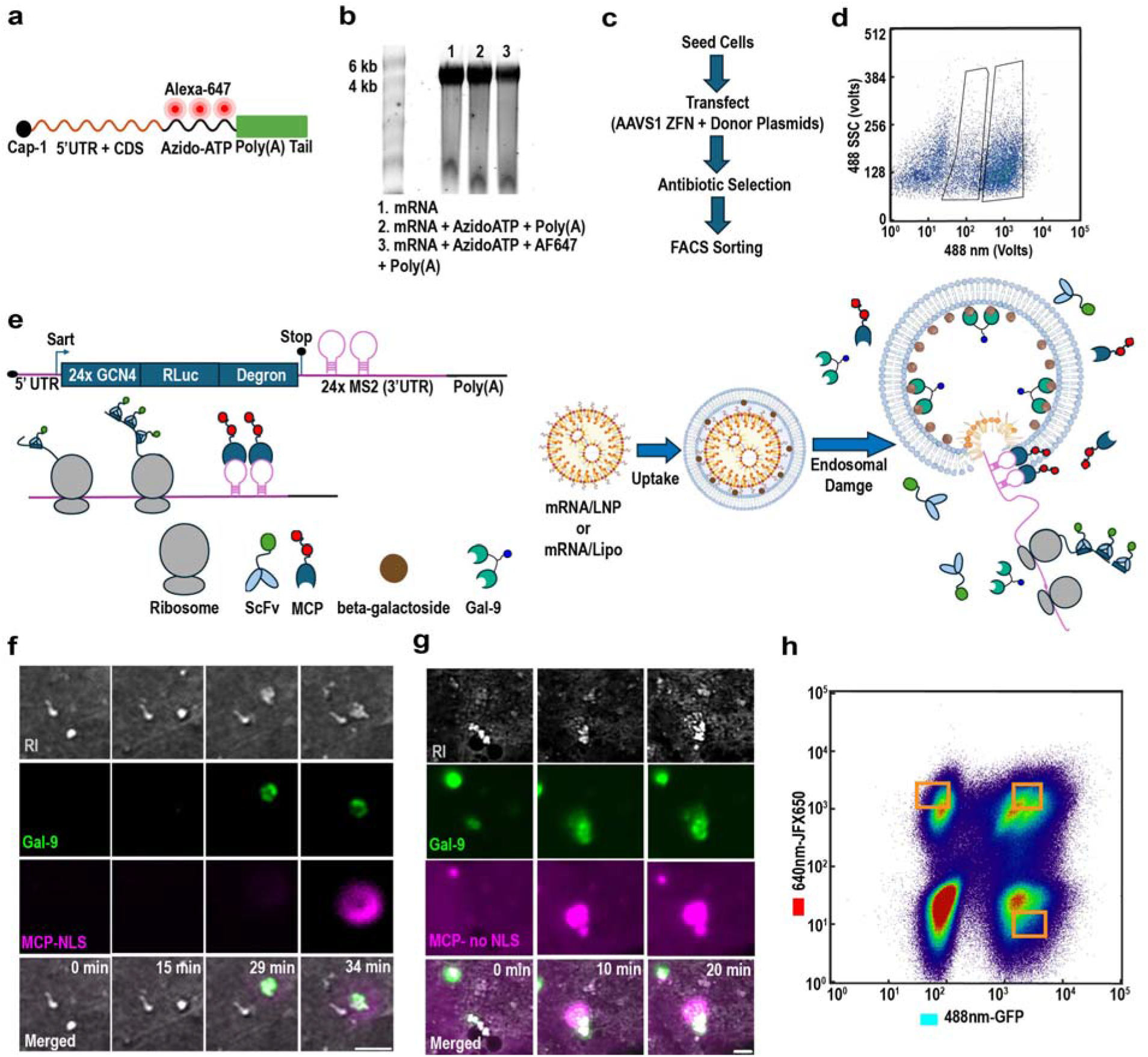
A reporter platform resolves endosomal damage, cytosolic mRNA exposure, and translation. **a,** Schematic of dCas9–Fok1 mRNA lacking a 3′ UTR and labelled with Alexa Fluor 647 before the poly(A) tail. **b,** RNA integrity assessed by 1% MOPS–formaldehyde denaturing gel electrophoresis before azido ATP addition, after azido ATP addition, and after fluorescent labeling. **c,** Workflow for generating stable reporter-cell populations by AAVS1-directed integration, antibiotic selection and fluorescence-activated cell sorting (FACS). **d,** FACS gating used to isolate mEGFP–Gal-9-expressing populations with different expression levels. **e,** SunTag–MS2 reporter design and detection scheme: Gal-9 marks endosomal damage, MCP reports cytosolic mRNA exposure, and ScFv reports nascent SunTag-containing polypeptides. **f,g,** Correlative RI and fluorescence imaging of U2OS cells expressing Gal-9 and MCP–Halo with (f) or without (g) a nuclear localization signal. MCP accumulation follows Gal-9 recruitment, and much of the exposed mRNA remains near the damage site. **h,** FACS gating used to isolate populations expressing MCP–Halo, ScFv–sfGFP, or both reporters. Scale bars, 2 µm (f,g).

**Extended Data Fig. 2.**
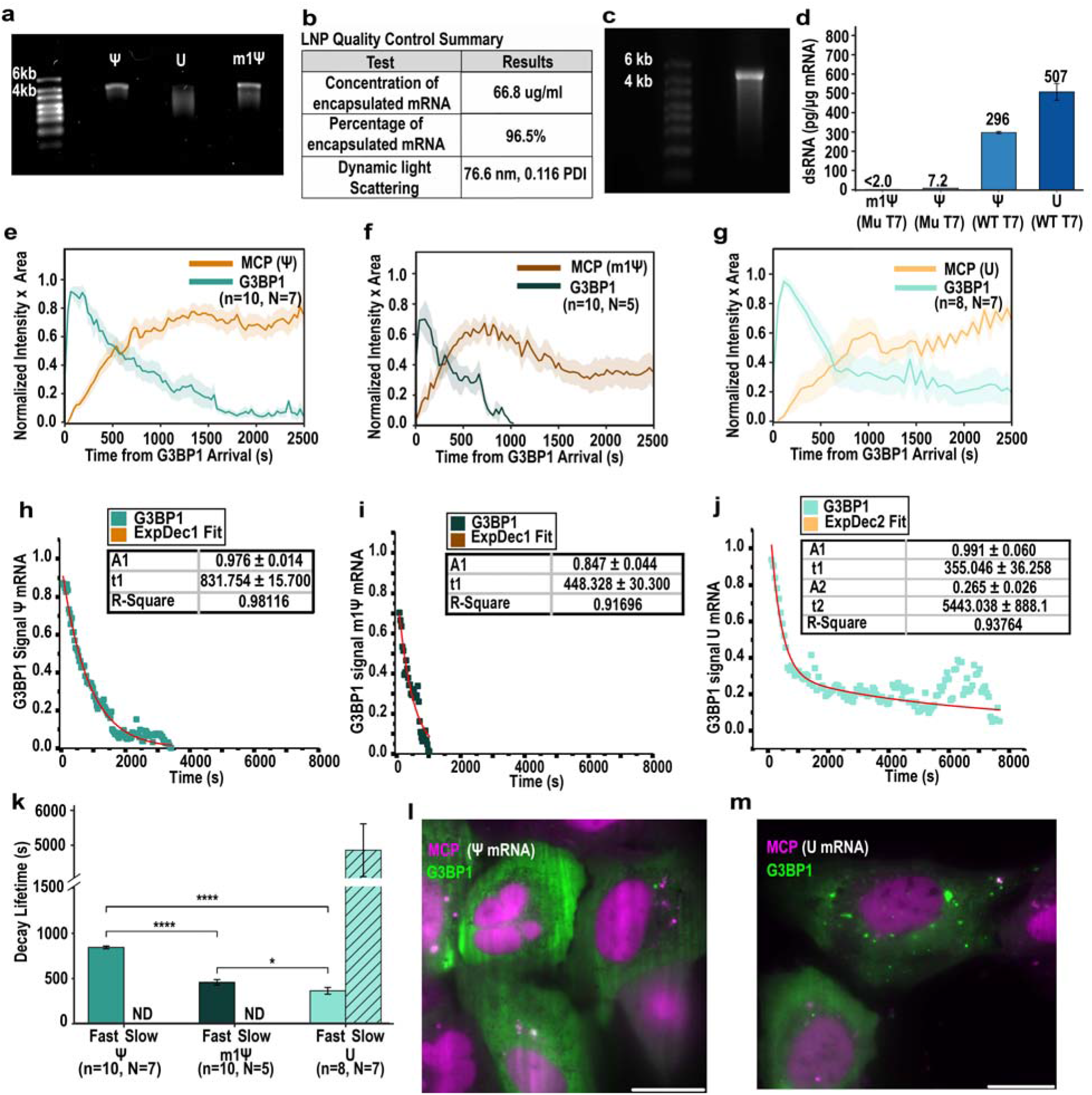
mRNA modification and dsRNA content show distinct G3BP1 disassembly kinetics. **a,** mRNA products synthesized with mutant T7 polymerase, assessed on a 1% MOPS–formaldehyde denaturing agarose gel. The prematurely terminated unmodified product was not used in the experiments. **b,** Quality-control measurements for SM-102 LNPs. **c,** Integrity of unmodified reporter mRNA synthesized with wild-type T7 polymerase. **d,** dsRNA content of the indicated mRNA preparations, measured by ELISA. Error bars indicate standard deviation (s.d). **e – g,** Normalized MCP and G3BP1 integrated intensities for Ψ-modified (e), m1Ψ-modified (f) and unmodified (g) mRNA. Shading indicates s.e.m. across events. **h – j,** Exponential fits and fitted parameters for G3BP1 decay under the corresponding mRNA conditions. **k,** Fast and slow G3BP1 decay lifetimes. Error bars indicate standard errors of fitted lifetimes. Fast-component lifetimes were compared by approximate two-sided Wald tests with Holm correction for three pairwise comparisons. Ψ: 10 events from 7 cells; m1Ψ: 10 events from 5 cells; unmodified: 8 events from 7 cells. **l,m,** Live-cell imaging 4 h after delivery of Ψ-modified (l) or dsRNA-containing unmodified (m) mRNA. G3BP1 accumulation is localized to mRNA-exposure sites for Ψ-modified mRNA, whereas unmodified mRNA also induces granules throughout the cell. Scale bars, 20 µm (l,m). Error bars indicate s.e.m. unless otherwise specified. N denotes the number of analyzed cells and n the number of analyzed events. For each reported n value, events were analyzed across at least three biological replicates unless specified otherwise. ns, not significant (P > 0.05); *P ≤ 0.05; **P ≤ 0.01; ***P ≤ 0.001; ****P ≤ 0.0001.

**Extended Data Fig. 3.**
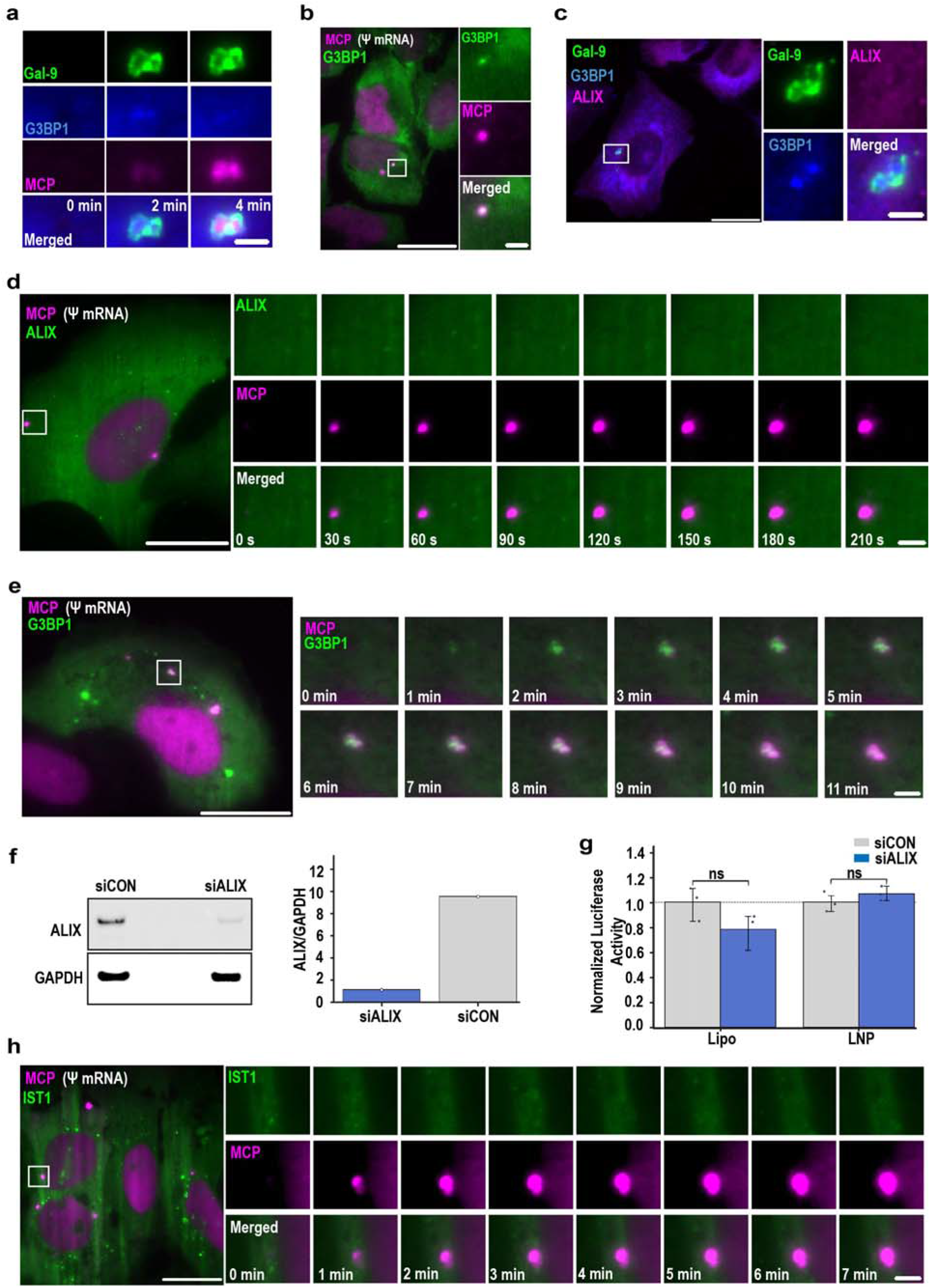
G3BP1 recruitment is not accompanied by ALIX or IST1 recruitment. **a,** Live-cell imaging of U2OS cells expressing Gal-9, MCP–Halo and G3BP1 after reporter-mRNA delivery. G3BP1 colocalizes with MCP-labeled mRNA in a region adjacent to the Gal-9-marked damage site. **b,** HILO imaging of MCP–Halo-expressing U2OS cells after delivery of Ψ-modified mRNA and immunostaining for G3BP1. **c,** U2OS cells expressing Gal-9 after mRNA delivery and immunostaining for G3BP1 and ALIX. **d,** Live-cell imaging of U2OS cells expressing ALIX and MCP–Halo after mRNA delivery, showing no detectable ALIX accumulation at MCP-positive sites. **e,** G3BP1 recruitment after calcium-chelator pretreatment. U2OS cells expressing MCP–Halo and mEGFP–G3BP1 were treated with 15 µM BAPTA-AM for 1 h, washed and transfected with Ψ-modified reporter mRNA. **f,** Immunoblot and quantification of ALIX depletion by siRNA, with GAPDH as the loading control. **g,** Normalized luciferase expression after ALIX depletion and delivery of mRNA with lipoplex (Lipo) or LNPs (n=3 biological replicates). **h,** Live-cell imaging of U2OS cells expressing GFP–IST1 and MCP–Halo after mRNA delivery, showing no detectable IST1 accumulation at MCP-positive sites. Boxed regions are shown at higher magnification. Scale bars, 2 µm (a), 20 µm (b–d, h, overviews) and 2 µm (b–d, h, magnified views). Statistical comparisons use two-sided unpaired Student’s t-tests; error bars indicate s.e.m. ns, not significant (P > 0.05); *P ≤ 0.05; **P ≤ 0.01; ***P ≤ 0.001; ****P ≤ 0.0001.

**Extended Data Fig. 4.**
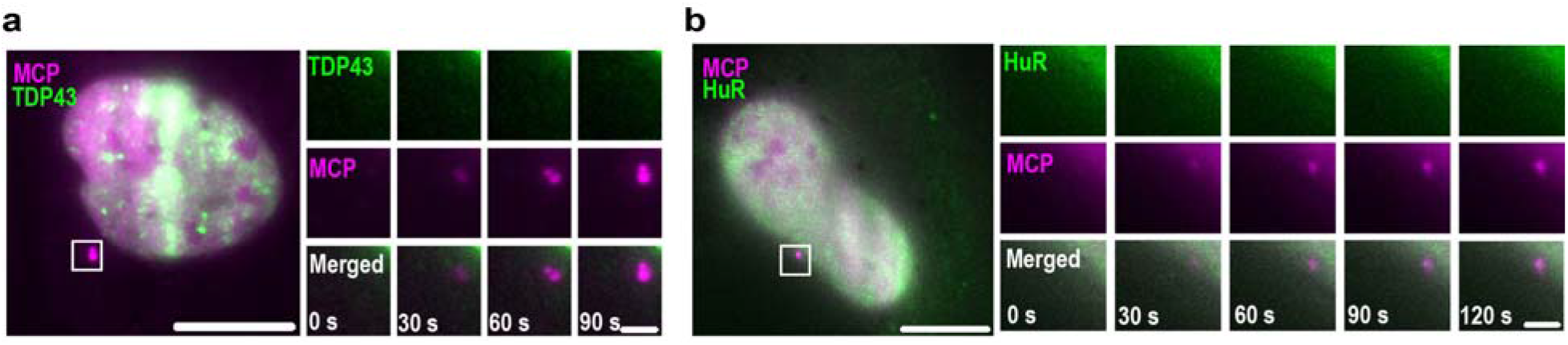
TDP-43 and HuR do not detectably accumulate at cytosolic mRNA-exposure sites. **a,** Time-lapse imaging of U2OS cells expressing MCP–Halo (magenta) and mEGFP–TDP-43 (green) after lipoplex-mediated delivery of Ψ-modified reporter mRNA. MCP accumulation marks cytosolic mRNA exposure without detectable TDP-43 recruitment. **b,** Corresponding imaging of U2OS cells expressing MCP–Halo (magenta) and mEGFP–HuR (green), showing MCP accumulation without detectable HuR recruitment. Boxed regions are shown at higher magnification at the indicated times. Scale bars, 10 µm (overviews) and 2 µm (magnified views).

**Extended Data Fig. 5.**
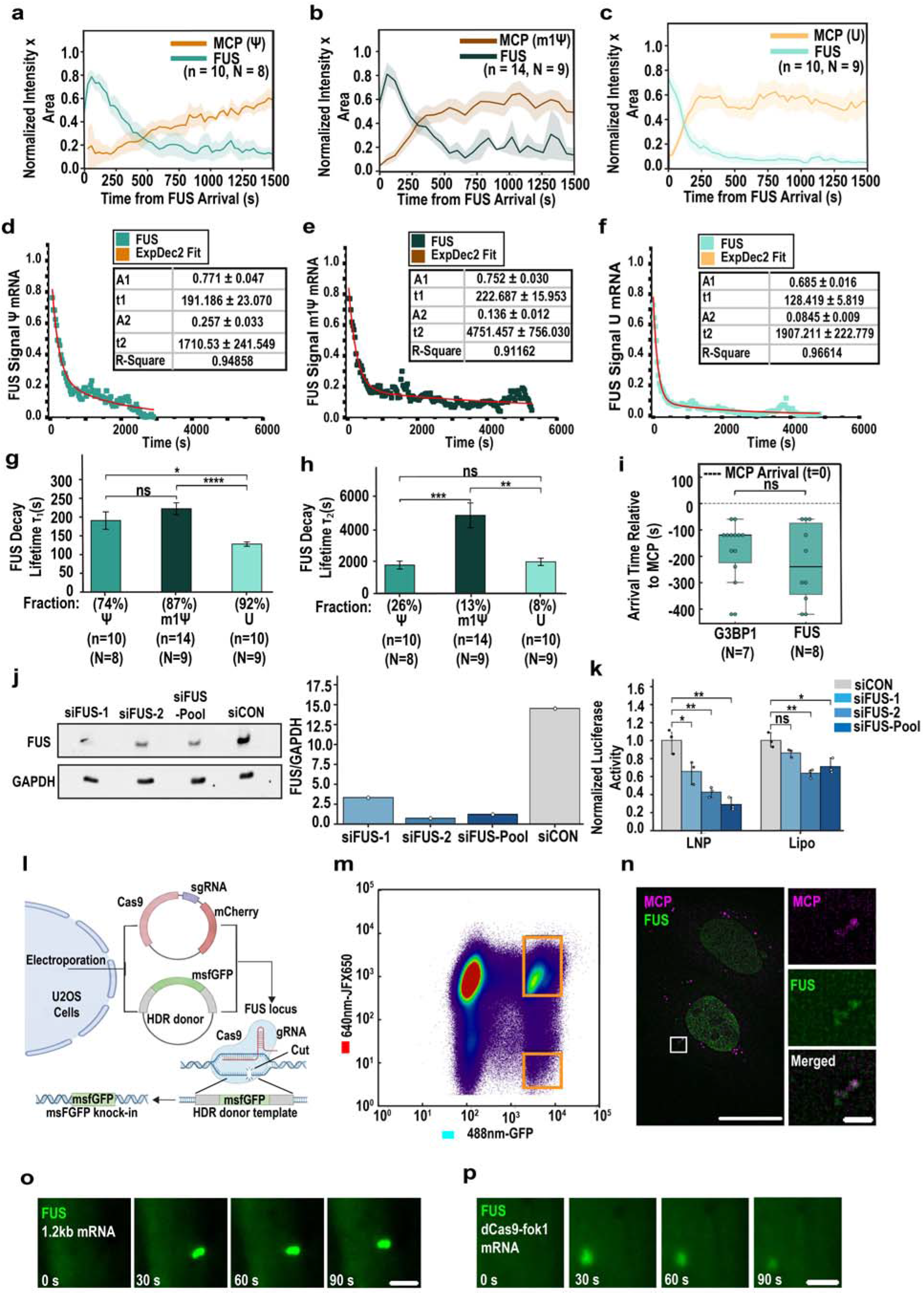
FUS recruitment kinetics, depletion controls, and reporter-cell line generation. **a – c,** Normalized FUS and MCP integrated intensities for Ψ-modified (a), m1Ψ-modified (b), and unmodified (c) mRNA. **d – f,** Double-exponential fits and fitted parameters for FUS decay under the corresponding mRNA conditions. **g,h,** Fast (τ, g) and slow (τ, h) FUS decay lifetimes. Error bars indicate standard errors of fitted lifetimes; percentages denote the fractional contributions of the two components. Approximate two-sided Wald tests with Holm correction were used for six pairwise comparisons across both panels. Ψ: 10 events from 8 cells; m1Ψ: 14 events from 9 cells; unmodified: 10 events from 9 cells. **i,** Arrival times of G3BP1 and FUS relative to MCP detection (t = 0), with 7 and 8 cells analyzed, respectively. **j,** Representative immunoblot and densitometric quantification of FUS depletion with individual or pooled siRNAs, with GAPDH as the loading control. **k,** Reporter expression after FUS depletion with the indicated siRNAs and mRNA delivery by LNPs or Lipofectamine. **l,** CRISPR–Cas9 strategy designed to introduce an N-terminal msfGFP tag at the FUS locus. **m,** FACS gating used to isolate msfGFP-positive populations with or without MCP–Halo expression. **n,** Confocal imaging of U2OS cells with endogenously tagged msfGFP–FUS after mRNA delivery, showing FUS accumulation at MCP-positive sites. **o,p,** FUS accumulation after lipoplex-mediated delivery of Ψ-modified 1.2-kb Renilla luciferase mRNA lacking the MS2 array (o) or Ψ-modified dCas9–Fok1 mRNA lacking a 3′ UTR (p) in U2OS cells stably expressing mEGFP-FUS. Scale bars, 20 µm (n, overview) and 2 µm (n, magnified views). Shading and other error bars indicate s.e.m. unless otherwise specified. Other comparisons use two-sided unpaired Student’s t-tests. N denotes the number of analyzed cells and n the number of analyzed events. For each reported n value, events were analyzed across at least three biological replicates unless specified otherwise. ns, not significant (P > 0.05); *P ≤ 0.05; **P ≤ 0.01; ***P ≤ 0.001; ****P ≤ 0.0001.

## Notes

https://github.com/walterlab-um/Endosomal_escape_of_RNAs/tree/main

## References

1. Hou, X., Zaks, T., Langer, R. & Dong, Y. Lipid nanoparticles for mRNA delivery. Nature Reviews Materials vol. 6 1078–1094 (2021).

2. Hunter, T. L. et al. In vivo CAR T cell generation to treat cancer and autoimmune disease. Science vol. 388 1311–1317 (2025).

3. Krienke, C. et al. A noninflammatory mRNA vaccine for treatment of experimental autoimmune encephalomyelitis. Science vol. 371 145–153 (2021).

4. Rurik, J. G. et al. CAR T cells produced in vivo to treat cardiac injury. Science vol. 375 91–96 (2022).

5. Dowdy, S. F. Endosomal escape of RNA therapeutics: How do we solve this rate-limiting problem? RNA vol. 29 396–401 (2023).

6. Dowdy, S. F., Setten, R. L., Cui, X.-S. & Jadhav, S. G. Delivery of RNA therapeutics: The great endosomal escape! Nucleic Acid Therapeutics vol. 32 361–368 (2022).

7. Chatterjee, S., Kon, E., Sharma, P. & Peer, D. Endosomal escape: A bottleneck for LNP-mediated therapeutics. Proceedings of the National Academy of Sciences vol. 121 e2307800120 (2024).

8. Chahal, G., Helbig, K., Parton, R. & Monson, E. The biology of endosomal escape: Strategies for enhanced delivery of therapeutics. ACS Nano vol. 20 1789–1813 (2026).

9. Sahin, U. et al. Individualized mRNA vaccines evoke durable T cell immunity in adjuvant TNBC. Nature vol. 651 1088–1096 (2026).

10. Sabnis, S. et al. A Novel Amino Lipid Series for mRNA Delivery: Improved Endosomal Escape and Sustained Pharmacology and Safety in Non-human Primates. Mol. Ther. 26, 1509– 1519 (2018).

11. Johansson, J. M. et al. Cellular and biophysical barriers to lipid nanoparticle mediated delivery of RNA to the cytosol. Nature Communications vol. 16 5354 (2025).

12. Kaushal, N. et al. Translational pharmacokinetic/pharmacodynamic model for mRNA-0184, an investigational therapeutic for the treatment of heart failure. Clinical and Translational Science vol. 17 e13894 (2024).

13. Munson, M. J. et al. A high-throughput Galectin-9 imaging assay for quantifying nanoparticle uptake, endosomal escape and functional RNA delivery. Communications Biology vol. 4 211 (2021).

14. Paramasivam, P. et al. Endosomal escape of delivered mRNA from endosomal recycling tubules visualized at the nanoscale. Journal of Cell Biology vol. 221 e202110137 (2022).

15. Custer, T. C. & Walter, N. G. In vitro labeling strategies for in cellulo fluorescence microscopy of single ribonucleoprotein machines. Protein Science vol. 26 1363–1379 (2017).

16. Chen, H. et al. Branched chemically modified poly(A) tails enhance the translation capacity of mRNA. Nature Biotechnology vol. 43 194–203 (2025).

17. Omo-Lamai, S. et al. Limiting endosomal damage sensing reduces inflammation triggered by lipid nanoparticle endosomal escape. Nature Nanotechnology vol. 20 1285–1297 (2025).

18. Karikó, K. et al. Incorporation of pseudouridine into mRNA yields superior nonimmunogenic vector with increased translational capacity and biological stability. Molecular Therapy vol. 16 1833–1840 (2008).

19. Karikó, K. & Weissman, D. Naturally occurring nucleoside modifications suppress the immunostimulatory activity of RNA: Implication for therapeutic RNA development. Curr. Opin. Drug Discov. Devel. 10, 523–532 (2007).

20. Anderson, B. R. et al. Incorporation of pseudouridine into mRNA enhances translation by diminishing PKR activation. Nucleic Acids Research vol. 38 5884–5892 (2010).

21. Bérouti, M. et al. Pseudouridine RNA avoids immune detection through impaired endolysosomal processing and TLR engagement. Cell 188, 4880–4895.e15 (2025).

22. Scacchetti, A. et al. Pseudouridine selects RNAs for extracellular transport. bioRxiv Preprint at 10.1101/2025.10.28.685086 (2025).

23. Kim, M. et al. Exogenous RNA surveillance by proton-sensing TRIM25. Science vol. 388 eads4539 (2025).

24. Bussi, C. et al. Stress granules plug and stabilize damaged endolysosomal membranes. Nature vol. 623 1062–1069 (2023).

25. Endolysosomal damage promotes intraluminal protein condensate formation that limits cytosolic leakage. Nat. Cell Biol. 10.1038/s41556-026-02119-z(2026) doi:10.1038/s41556-026-02119-z.

26. Duran, J. et al. Calcium signaling from damaged lysosomes induces cytoprotective stress granules. The EMBO Journal vol. 43 6410–6443 (2024).

27. Glauninger, H., Wong Hickernell, C. J., Bard, J. A. M. & Drummond, D. A. Stressful steps: Progress and challenges in understanding stress-induced mRNA condensation and accumulation in stress granules. Molecular Cell vol. 82 2544–2556 (2022).

28. Nosella, M. L. & Forman-Kay, J. D. Phosphorylation-dependent regulation of messenger RNA transcription, processing and translation within biomolecular condensates. Curr. Opin. Cell Biol. 69, 30–40 (2021).

29. Fusco, D. et al. Single mRNA Molecules Demonstrate Probabilistic Movement in Living Mammalian Cells. Curr. Biol. 13, 161–167 (2003).

30. Pitchiaya, S. et al. Dynamic recruitment of single RNAs to processing bodies depends on RNA functionality. Molecular Cell vol. 74 521–533.e6 (2019).

31. Mateju, D. et al. Single-molecule imaging reveals translation of mRNAs localized to stress granules. Cell vol. 183 1801–1812.e13 (2020).

32. Tanenbaum, M. E., Gilbert, L. A., Qi, L. S., Weissman, J. S. & Vale, R. D. A protein-tagging system for signal amplification in gene expression and fluorescence imaging. Cell vol. 159 635–646 (2014).

33. Yang, H. et al. KLIPP - a precision CRISPR approach to target structural variant junctions in cancer. Preprint at 10.1101/2023.05.10.540176 (2023).

34. Wittrup, A. et al. Visualizing lipid-formulated siRNA release from endosomes and target gene knockdown. Nature Biotechnology vol. 33 870–876 (2015).

35. Choi, H. et al. Secretome translation shaped by lysosomes and lunapark-marked ER junctions. Nature vol. 649 227–236 (2026).

36. Bertrand, E. et al. Localization of ASH1 mRNA particles in living yeast. Molecular Cell vol. 2 437–445 (1998).

37. Banaszynski, L. A., Chen, L., Maynard-Smith, L. A., Ooi, A. G. L. & Wandless, T. J. A rapid, reversible, and tunable method to regulate protein function in living cells using synthetic small molecules. Cell vol. 126 995–1004 (2006).

38. Trepotec, Z., Geiger, J., Plank, C., Aneja, M. K. & Rudolph, C. Segmented poly(A) tails significantly reduce recombination of plasmid DNA without affecting mRNA translation efficiency or half-life. RNA vol. 25 507–518 (2019).

39. Tang, Q. et al. Engineered T7 RNA polymerase reduces dsRNA formation by lowering terminal transferase and RNA-dependent RNA polymerase activities. The FEBS Journal vol. 292 3205–3223 (2025).

40. Freibaum, B. D. et al. Identification of small molecule inhibitors of G3BP-driven stress granule formation. Journal of Cell Biology vol. 223 e202308083 (2024).

41. G3BP1 transcriptomics data - The Human Protein Atlas. https://www.proteinatlas.org/ENSG00000145907-G3BP1/summary/rna.

42. Jin, H. et al. Systematic transcriptional analysis of human cell lines for gene expression landscape and tumor representation. Nat. Commun. 14, 5417 (2023).

43. Xue, Y. C. et al. FUS/TLS suppresses enterovirus replication and promotes antiviral innate immune responses. Journal of Virology vol. 95 e00304–21 (2021).

44. Yasuda, K. et al. The RNA-binding protein Fus directs translation of localized mRNAs in APC-RNP granules. J. Cell Biol. 203, 737–746 (2013).

45. Adumeau, L. et al. Condensate corona–nanoparticle complexes transfer functional biomolecules between cells. Nature Materials vol. 25 1045–1057 (2026).

46. Kamelgarn, M. et al. Proteomic analysis of FUS interacting proteins provides insights into FUS function and its role in ALS. Biochimica et Biophysica Acta (BBA) - Molecular Basis of Disease vol. 1862 2004–2014 (2016).

47. Maugeri, M. et al. Linkage between endosomal escape of LNP-mRNA and loading into EVs for transport to other cells. Nature Communications vol. 10 4333 (2019).

48. Cornebise, M. et al. Discovery of a novel amino lipid that improves lipid nanoparticle performance through specific interactions with mRNA. Advanced Functional Materials vol. 32 2106727 (2022).

49. Yang, J. & Gao, F. Pharmacological modulation of stress granules via G3BP1/2: A pathway to treat cancer, inflammatory disease, and neurodegeneration. Frontiers in Pharmacology vol. 17 1780146 (2026).

50. Zhang, Y. et al. Alphaviral capsid proteins inhibit stress granule assembly via competitive RNA binding with G3BP1. Advanced Science vol. 13 e17009 (2026).

51. Ku, P.-I., Bendjennat, M., Ballew, J., Landesman, M. B. & Saffarian, S. ALIX Is Recruited Temporarily into HIV-1 Budding Sites at the End of Gag Assembly. PLoS ONE 9, e96950 (2014).

52. Clippinger, A. K. et al. IST1 regulates select recycling pathways. Traffic 25, e12921 (2024).

53. Berg, S. et al. ilastik: interactive machine learning for (bio)image analysis. Nat. Methods 16, 1226–1232 (2019).

54. Halder, B. et al. ER tethering and active transport govern condensate diffusion during hyperosmotic stress. Genome Biol. 27, 151 (2026).

